# Comprehensive Quantification of Hepatic Fuel Usage with *in vivo* ^13^C Metabolic Flux Analysis

**DOI:** 10.64898/2026.12.05.771579

**Authors:** Bo Yuan, Özlem Tok, Kaitlyn Hung, Yanshan Liang, Will Doxsey, Young Yon Kwon, Sheng Tony Hui

## Abstract

Liver plays a central role in mammalian metabolism, but what fuel sources it uses remains incompletely resolved. Here, leveraging a comprehensive in vivo ^13^C tracing dataset, we applied the ^13^C-based metabolic flux analysis (MFA) framework to systematically quantify fluxes on a liver-focused whole-body energy metabolic network, resulting in a near-complete, quantitative description of hepatic fuel usage in fasted and fed mice. During fasting, circulating free fatty acids and hepatic intracellular triacylglycerols provided the vast majority of the hepatic fuel. As the animal transitioned to the fed state, carbohydrates including glucose and lactate surprisingly remained a minor fuel source in the liver. Despite a significant decrease in total β-oxidation, hepatic triacylglycerols continued to be an important fuel source. Instead, dietary amino acids became the dominant hepatic fuel during feeding. These findings redefine the hepatic fuel usage in physiological states, and establish a quantitative framework for investigating hepatic energy metabolism in metabolic diseases.

## INTRODUCTION

Liver plays a central role in mammalian metabolism. Understanding its fuel use is crucial for elucidating hepatic metabolism, energy homeostasis, and metabolic diseases, but has remained controversial to date. The mainstream notion holds that in the liver, circulating fatty acids are the primary fuel during the fasting state, and glucose becomes the main fuel in the postprandial state.^1–5^ This fatty acid–glucose fuel switch during fasting–feast cycles is indeed a classic paradigm for most peripheral tissues.^6,7^ Beyond this standard belief, however, supplementary or contradictory views about hepatic fuel usage exist. For example, circulating amino acids during the fasting state,^8^ dietary amino acids during the fed state,^8–10^ are considered important or dominant hepatic fuels, and glucose at the fed state is considered an insignificant hepatic fuel.^10,11^ In fact, various mixtures of conceptions above coexist in literature, and there is no established consensus about the liver fuel utilization at different nutritional states.

A common approach to study hepatic metabolism is to measure metabolite concentration changes in the culture medium and hepatocyte or liver slices in an in vitro or ex vivo setup. These experiments clearly do not always recapitulate the in vivo metabolism.^12^ Alternatively, fuel usage may be gauged in vivo by measuring metabolite concentrations in the arterial–venous–portal blood and the “splanchnic respiratory quotient”, followed by mass balance and stoichiometric analysis.^8,10^ This classic arteriovenous balance technique yet only provides net fluxes (e.g., a metabolite may be produced and consumed at the same time) and lacks the resolution to reveal pathway-specific details of hepatic metabolism. Besides these techniques, the omics technologies provide critical regulatory insight into the fuel utilization.^2,13^ However, the concentration of the biological molecules do not necessarily reflect the metabolic fluxes. For example, it has been reported that widespread dissociations exist between lipogenic activity and content of the associated mRNA and protein machineries in hepatocyte and adipose tissue.^14,15^

^13^C isotope tracing with isotopomer or isotopologue distribution analysis is another vital approach to quantitatively elucidate hepatic energy metabolism.^16–22^ Positionally labeled tracers allow for intuitive interpretation of the isotopic labeling using relatively simple flux models to generate clear mechanistic insight. For example, liver perfusion with hyperpolarized [1-^13^C]pyruvate,^16^ or infusion of [1-^13^C]acetate in clinical settings,^17^ coupled with NMR analysis, has indicated pyruvate’s dominant entry into the TCA cycle via pyruvate carboxylase (PC) and that the PC-mediated anaplerosis operates at a significantly higher flux than the TCA cycle in the liver in the fasted state. Most of these studies however were only able to determine fluxes or ratios of fluxes for a small number of reactions. In addition, carbon scrambling in the TCA cycle and tracer recycling in vivo can complicate isotope labeling patterns beyond what simple flux models adequately capture.

In comparison, the classic ^13^C-based metabolic flux analysis (MFA) approach leverages a rigorous framework of mathematical modeling and computer simulation to quantify reaction fluxes in extended metabolic networks.^23,24^ With this approach, data from experiments using different tracers can be readily integrated for more accurate flux calculations.^25^ While MFA has been mostly employed in the in vitro settings, it has started to be applied to study in vivo mammalian metabolism in pioneering works.^18–21^ For example, with infusion of [U-^13^C]-lactate and [U-^13^C]-propionate in mice, along with tracing using ^2^H_2_O, Young et al. quantified fluxes throughout the hepatic TCA cycle and gluconeogenesis.^20^ In particular, this work highlighted active tracer cycling between liver and extrahepatic compartments, and underscored the importance of a systemic modeling approach in isotopic tracing. Due to the limited number of tracers used, however, there is still a lack of a detailed understanding of substrate-specific utilization by the liver as fuel supply at different physiological states.

In our prior studies, we traced an array of ^13^C-labeled circulating nutrients to blood and tissue metabolites in both fasting and fed mice, and created an organism-level metabolic flux model of circulating nutrients.^6,26^ Here in this work, with additional tracing of circulating and dietary nutrients, we applied the MFA framework to this large tracing dataset and developed an in-depth quantitative understanding of hepatic fuel usage. Strikingly, carbohydrates including glucose and lactate remain a minor fuel for the liver regardless of the feeding status. Instead, liver energy is sustained by circulating fatty acids as well as hepatic intracellular triacylglycerols (TAGs) during the fasting state, and by dietary ketogenic amino acids and to a lesser extent hepatic TAGs during the fed state. Therefore, we redefine the paradigm of hepatic fuel usage in physiological states, and provide a quantitative framework to study hepatic energy metabolism in pathological conditions.

## RESULTS

### Construction of a liver-focused whole-body energy metabolic network

To determine the hepatic fuel usage, our strategy was to systematically quantify fluxes from all major nutrients to the liver TCA cycle. For this, we created a whole-body metabolic network comprising the liver, a lumped compartment consisting of all peripheral tissues, and the blood circulation (**Figure 1A**). The metabolic pathways in this model cover the TCA cycle, gluconeogenesis and glycogenolysis, and the exchange of the top 9 circulating metabolites between blood and hepatic and peripheral tissues. Glycolysis is a minor contributor in energy generation,^27^ and thus for simplicity was not considered for the liver in our metabolic network. It is however included in the peripheral tissues because glycolysis from both circulating glucose and peripheral glycogen is an important and direct source of circulating lactate, an important fuel source.^28^ As the network allows exchange of metabolites between the blood circulation and tissues, systemic futile cycles between storage pools and circulating nutrients, such as the prominent triacylglycerol-fatty acid (TAG-FA) cycle and protein-amino acids cycles,^26^ were included in the model. CO_2_ was assumed to be in equilibrium through all compartments in the system. Thus, we set up a minimal network for the liver energy metabolism that covers utilization of all major energy nutrients and is constrained with metabolism at peripheral tissues and the systems level.

**Figure 1.**
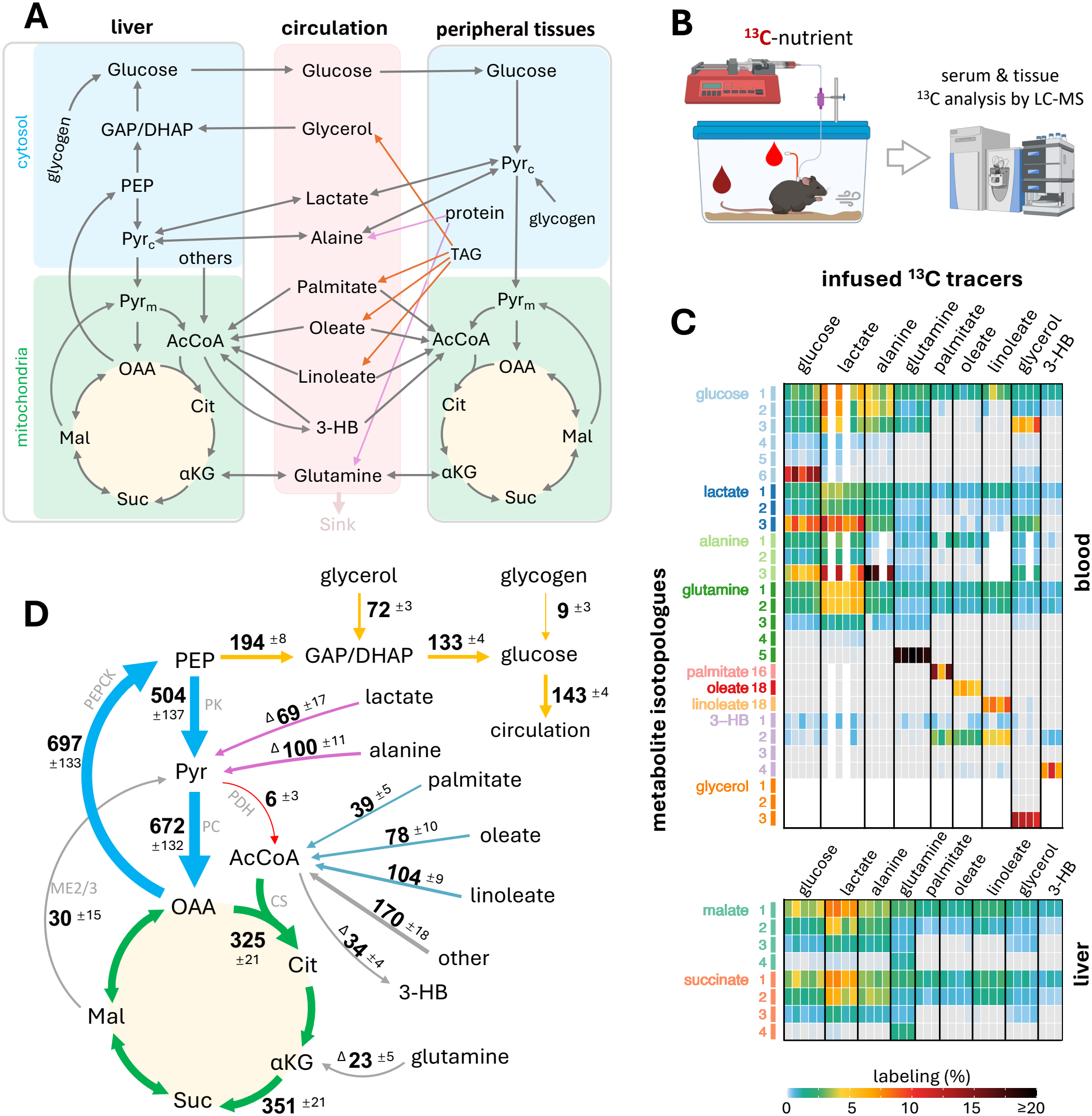
In vivo ^13^C metabolic flux analysis (MFA) of hepatic energy metabolism in fasting. **(A)** Liver-focused whole-body metabolic network constructed for the MFA model. **(B)** Infusion of ^13^C-nutrients with non-perturbative doses in conscious and unconstrainted mice. **(C)** The isotopologue distributions of blood and liver metabolites under the steady state of infusion of the top nine ^13^C-labeled circulating nutrients. Each single vertical slice in the heatmap represents an animal replicate. Data is reanalyzed from Hui **et al**.^6^ **(D)** Flux model of hepatic energy metabolism in fasting. Fluxes are in units of nmol **<u>product molecules</u>** / min / g body weight; e.g., 39 nmol acetyl-CoA is produced per min and per gram of body weight from circulating palmitate. Flux values are displayed as center of the 95% confidence interval (and may not perfectly follow stoichiometric mass balance due to asymmetric confidence interval) ± SEM. Interchangeable reactions (e.g., between lactate and pyruvate) are presented as net forward reactions and noted with ^Δ^ superscript. Abbreviations in (A) and (D): PC, pyruvate carboxylase; PDH, pyruvate dehydrogenase; CS, citrate synthase; PEPCK, phosphoenolpyruvate carboxykinase; PK, pyruvate kinase; ME2/3, malic enzyme 2/3; AcCoA, acetyl-CoA; Cit, citrate; αKG, α-ketoglutarate; Suc, succinate; Mal, malate; OAA, oxaloacetate; Pyr_c_ and Pyr_m_, pyruvate in the cytosol and mitochondria, respectively; PEP, phosphoenolpyruvate; GAP, glyceraldehyde-3-phosphate; DHAP, dihydroxyacetone-3-phosphate; 3-HB, 3-hydroxybutyrate.

### ^13^C-MFA of the metabolic network

To determine fluxes on the metabolic network we constructed, we leveraged our previously generated in vivo isotope tracing results and applied the ^13^C-MFA framework to them. This dataset consists of results from both fasted and fed mice. For easier description of our flux analysis procedure and results, we first focus on the fasted state, where mice were fasted from 8 am – 2 pm before being infused separately ^13^C-tracers of the top nine most abundant circulating nutrients (**Figure 1B**). Isotopologue distribution of circulating metabolites and liver TCA cycle intermediates malate and succinate under each infusion were then measured (**Figure 1C**).

To infer fluxes on the metabolic network from these data, we used the classic MFA framework.^29^ As illustrated in **Figure S1A**, the framework is an optimization process that starts from randomly assigned fluxes for reactions in the network and then searches for the set of fluxes that generates the simulated metabolite labeling patterns matching the measured patterns as closely as possible. For our whole-body metabolic network, each round of flux-searching process started from randomly assigned flux values (**Figure S1B**). It then simulated metabolite isotopologue distributions for all metabolites in the network based on these initial flux values and compared the simulated labeling patterns with the experimental measurement. A sensitivity matrix was calculated to measure how small changes in the fluxes would affect the simulated labeling, and this information guided adjustments to the initial fluxes, which were then used for simulating labeling patterns again. The simulations and flux updates were repeated until the flux values converged (**Figure S1C**) and the discrepancy between simulated and measured labeling patterns reached its minimum (**Figure S1D**). Details of the computational procedure are provided in the method section and **Supplementary Notes**. The labeling patterns simulated using the best-fit flux set closely matched the experimental measurements (**Figure S1E**), supporting the consistency of the inferred fluxes with the measured isotope-tracing data.

### Circulating free fatty acids are a major fuel source for liver during fasting

To interpret the flux results for understanding of fuel usage, it is important to note that acetyl-CoA is the only direct oxidative substrate for the TCA cycle and its sources reflect closely the fuel supplies to the TCA cycle. Other direct TCA substrates (e.g., pyruvate and glutamate) are for “anaplerotic” purposes and the 4-carbon units derived from them (e.g., oxaloacetate and alpha-ketoglutarate, respectively) serve as biomass precursors. A minor exception to the rule that acetyl-CoA is the only direct oxidative TCA substrate is that one of the 5 carbons in alpha-ketoglutarate is oxidized for energy production.

Examining the fluxes to acetyl-CoA, our result confirms the mainstream notion that in the fasting state, circulating free fatty acids are the major source of acetyl-CoA in the liver. Among the top three circulating fatty acids, linoleate generates the largest flux for β-oxidation, followed by oleate and palmitate (**Figure 1D**). Glucose is instead a minimal fuel source, limited by pyruvate’s oxidation into acetyl-CoA via pyruvate dehydrogenase (PDH). Pyruvate instead enters the TCA cycle through the anaplerotic pyruvate carboxylase (PC) to generate oxaloacetate. Oxaloacetate is then processed by phosphoenolpyruvate carboxykinase (PEPCK) to either support gluconeogenesis or routed through a highly active pyruvate cycle that is closed by pyruvate kinase (PK) and PC. This futile cycle proceeds at a substantially higher flux than the TCA cycle (**Figure 1D**), as reported by literature.^16,17,20,30–34^ The minimal flux through PDH also indicates that lactate or amino acids (e.g., alanine) that are metabolized into pyruvate were a minor fuel in liver during the fasting state.

### Hepatic TAGs are an important fuel source for liver during fasting

During the fasting state, while free fatty acids are the most important fuel source for acetyl-CoA production, a significant fraction of acetyl-CoA sources remained unidentified based on tracing of the top nine circulating nutrients (**Figure 1D**). Meanwhile, carbohydrates are a minor fuel source, and many circulating amino acids have been shown in our previous isotope tracing work to label minimally the liver TCA cycle.^6^ As such, we hypothesized that hepatic TAGs represent an important but unrecognized fuel source.

To test this hypothesis, we used a ^13^C pulse-and-chase kinetic tracing approach (**Figure 2A**). During the pulse stage, we maintained constant infusion of U-^13^C linoleate in conscious and unconstrained mice, and measured at various time points the labeling of potential fuel sources, including hepatic TAGs, circulating linoleate, and other circulating nutrients, as well as the TCA cycle intermediates malate and succinate. Serum linoleate quickly reached isotopic steady state within one hour. In comparison, hepatic TAG-linoleate labeling continued to increase with single-exponential kinetics, approaching the asymptote of serum linoleate labeling at 10 – 12 h (**Figure 2B**). Interestingly, the increase in TAG labeling was concurrent with a continued increase in malate and succinate labeling (**Figure 2C**). As circulating linoleate labeling was steady after the first hour, the simultaneous increase in hepatic TAGs and TCA intermediate labeling indicates the use of hepatic TAGs as an important fuel in the liver.

**Figure 2.**
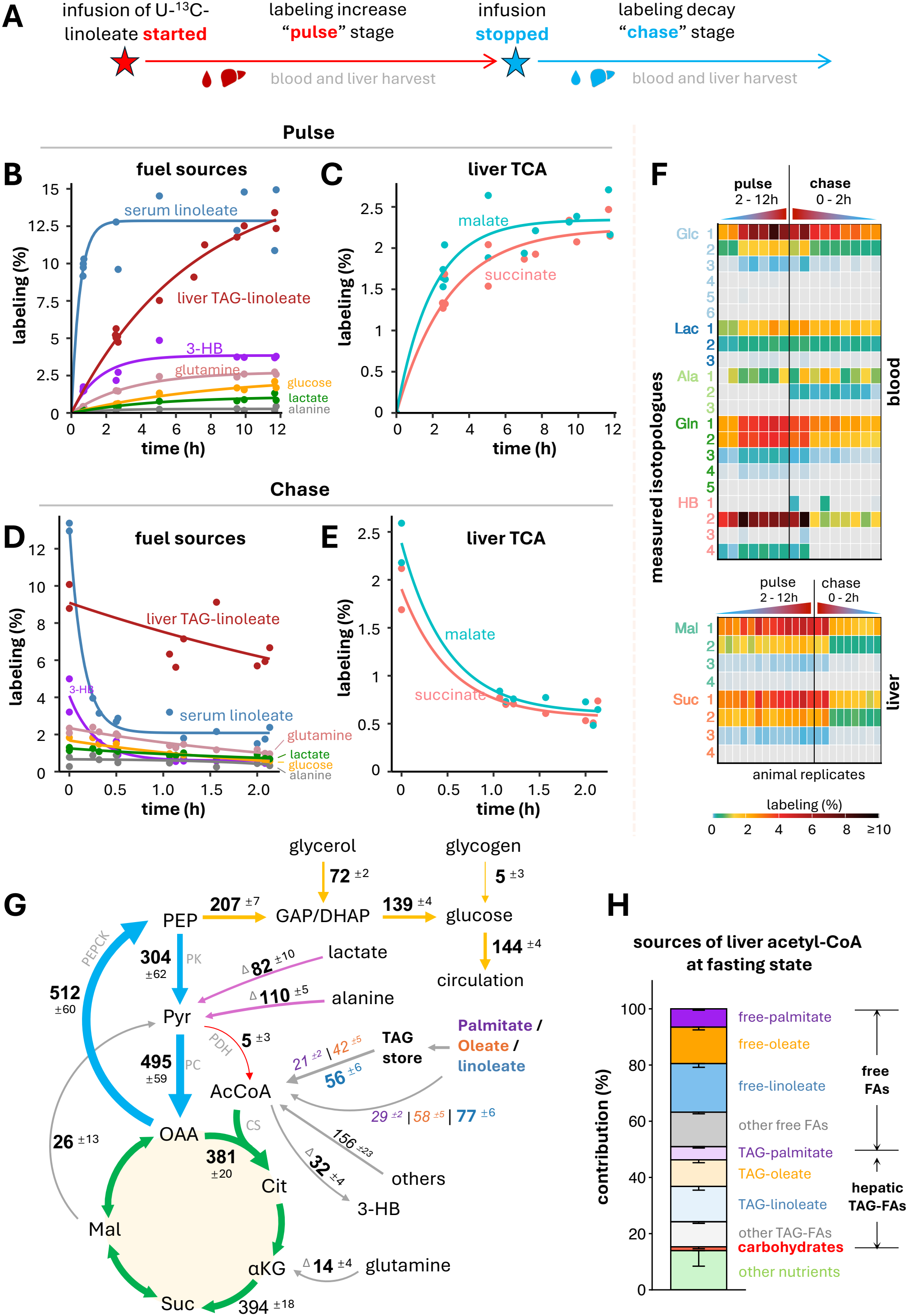
Circulating fatty acids and hepatic TAGs are the major fuel sources in the liver during fasting. **(A)** A pulse-chase strategy that employs the infusion of U-^13^C-linoleate infusion to label hepatic TAGs and trace its contribution to TCA cycle in the liver. (**B-C**) Labeling kinetics in fuel source metabolites (B) and liver TCA cycle intermediates (C) during the “pulse” stage with constant infusion of U-^13^C-linoleate to the mice. (**D-E**) Labeling kinetics in fuel source metabolites (D) and liver TCA cycle intermediates (E) during the “chase” stage after the termination of an 8 hour-infusion of U-^13^C-linoleate to the mice. All data in (B-E) are presented as the weighted average carbon labeling. **(F)** Isotopologue distribution in serum fuel source metabolites and liver TCA cycle intermediates during the pulse – chase tracing. The isotopologue data was used for calculating the weighted average carbon labeling presented in B-E. Linoleate was either non-labeled or fully labeled and not displayed. Data from mice with both serum and liver data collected (n=12) were fitted to the expanded MFA model. **(G)** Expanded full flux model of hepatic energy metabolism in fasting. Fluxes are in units of nmol **product** molecules / min / g body weight, and shown as center of the 95% confidence interval ± SEM. Interchangeable reactions are presented as net forward reactions and noted with Δ superscript. Refer to Figure 1 caption for abbreviations. **(H)** Sources of acetyl-CoA in the liver during fasting.

To further examine this hypothesis, we continued with analysis of the chase-phase of the experiment, i.e., after stopping the 8-hr infusion of U-^13^C linoleate, we monitored the decay of labeling in serum and hepatic metabolites. The decrease in serum linoleate labeling was rapid, whereas the decrease in hepatic TAG-linoleate labeling was much slower (**Figure 2D**). The decay rates of hepatic malate and succinate were midway between those of serum linoleate and TAG-linoleate (**Figure 2E**), again supporting the use of hepatic TAGs as a fuel source in the liver.

During the U-^13^C linoleate pulse-chase tracing, while the labeled form of linoleate in serum and hepatic TAG remained fully labeled, glucose and lactate were labeled with diverse patterns and further contributed via the active PC pathway to the labeling complexity in TCA cycle intermediates (**Figure 2F**). To accurately quantify and deconvolute the β-oxidation from circulating linoleate and hepatic intracellular TAG-linoleate, we expanded our base MFA model by incorporating these pulse-chase isotopologue distribution data. For oleate and palmitate in their circulating or hepatic TAG forms, we estimated their β-oxidation based on their contribution relative to linoleate in the base model, and approximated the β-oxidation of other fatty acids based on their relative concentrations in serum. Details of the computational procedure are provided in the **Supplementary Notes**. This expanded model generated results consistent with the base model (e.g., pyruvate remained a minimal fuel source) (**Figure 2G, S2**). In addition, our model shows that circulating fatty acids and hepatic intracellular TAG each contribute to about 40% or collectively more than 80% of total acetyl-CoA production in the liver (**Figure 2H**).

### Carbohydrates remain a minor fuel supply to liver during feeding

We next sought to quantitatively analyze hepatic fuel usage in fed state. To establish fed state, we employed a refeeding strategy where after a daytime fasting of the animals starting at 8 am, we restored their food access at 7 pm and performed measurements after 2-3 hours of feeding at 9-10 pm. In our previous work, we infused the six most abundant ^13^C-labeled circulating nutrients to these mice, and measured the isotopologue distribution of circulating metabolites and liver TCA cycle intermediates (**Figure 3A**). Our analysis showed that, compared with the fasted state, blood glucose circulatory turnover (i.e., rate of appearance) increased by 2.7-fold, whereas ketogenesis decreased by 3-fold and glycerol-driven gluconeogenesis decreased by 40% during feeding, confirming that the fed state was being probed. Although glucose has been well considered a major hepatic fuel during the fed state, our analysis surprisingly suggested that it remained a minor fuel source in the liver. Despite a multi-fold increase in PDH flux during feeding, this flux remained small relative to TCA cycle activity, accounting for less than 10% of total acetyl-CoA production (**Figure 3B, S3**). This result suggests that glucose and carbohydrates in general remain a minor fuel source for the liver throughout the entire diurnal cycle.

**Figure 3.**
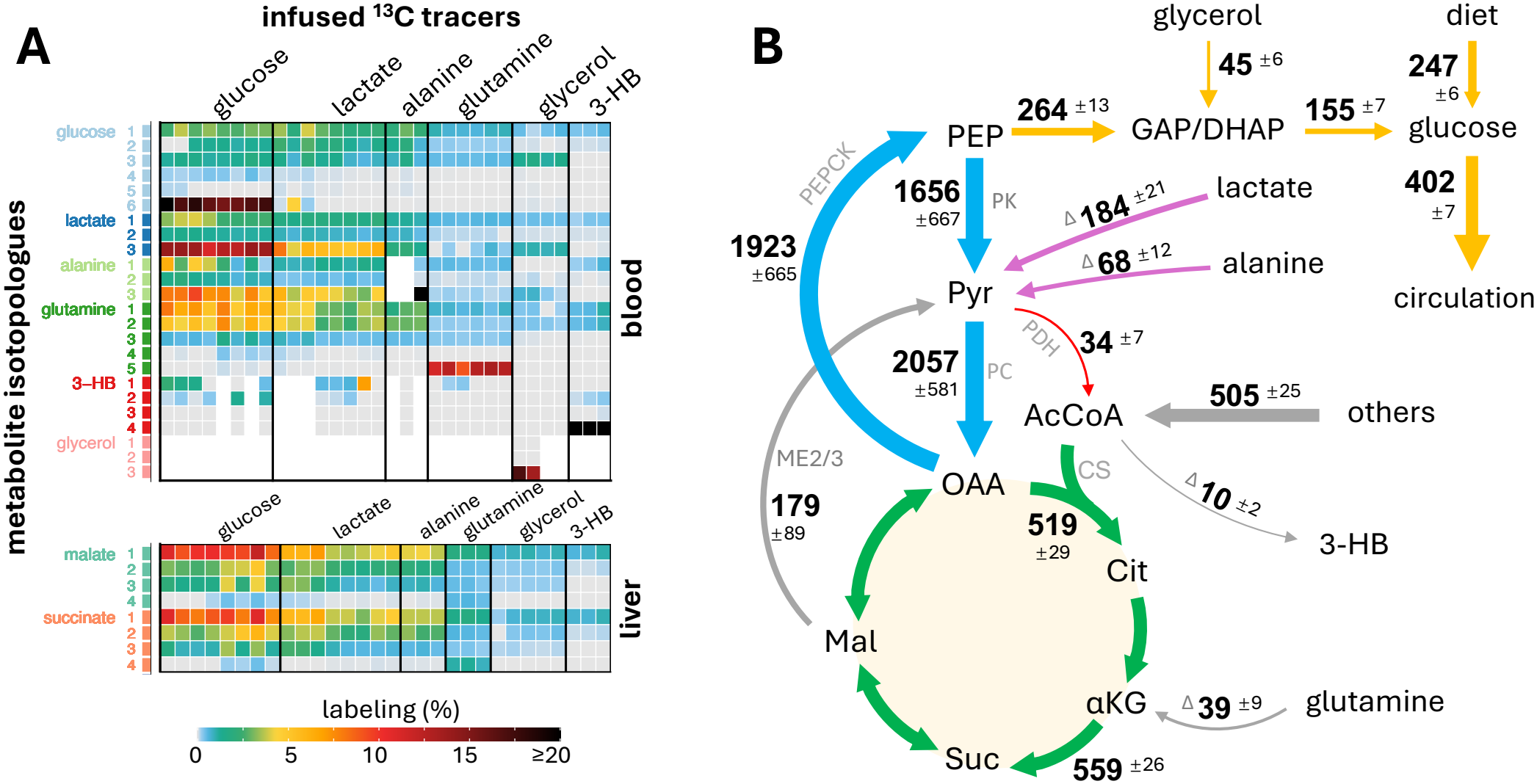
Carbohydrates remain a minor fuel source in liver during feeding. **(A)** The isotopologue distribution of blood and liver metabolites under the steady state of infusion of the top six ^13^C-labeled circulating nutrients. Each single vertical slice in the heatmap represents an animal replicate. Data is reanalyzed from Hui **et al**.^6^ **(B)** A base model of hepatic energy metabolism in the fed state. Fluxes are in units of nmol **product** molecules / min / g body weight, and shown as center of the 95% confidence interval ± SEM. Interchangeable reactions are presented as net forward reactions and noted with Δ superscript. Refer to Figure 1 caption for abbreviations.

### Hepatic TAGs remain an important fuel source for liver during feeding

As carbohydrates are a minor contributor to hepatic fuel during feeding, we next investigated the contribution of β-oxidation from circulating free fatty acids and hepatic TAGs. To this end, we performed a ^13^C-linoleate pulse-chase tracing in the fed state similar to that employed for the fasting state, and measured the labeling of linoleate in its circulating and hepatic TAG forms (**Figure 4A**) and labeling of TCA cycle intermediates malate and succinate (**Figure 4B**). To vigorously quantify and delineate the β-oxidation of circulating free fatty acids and hepatic TAGs in the fed mice, as in the case of fasted state, we expanded our MFA model for the fed state by incorporating the isotopologue distribution of linoleate in its free and hepatic TAG forms (either fully labeled or non-labeled), and in other circulating nutrients and TCA cycle intermediates during the pulse-chase (**Figure 4C**). Our model showed that hepatic TAGs remain an important fuel source, contributing to 28% of hepatic energy expenditure, while the contribution from free fatty acids is reduced to about 15% (**Figure S4A-C**).

**Figure 4.**
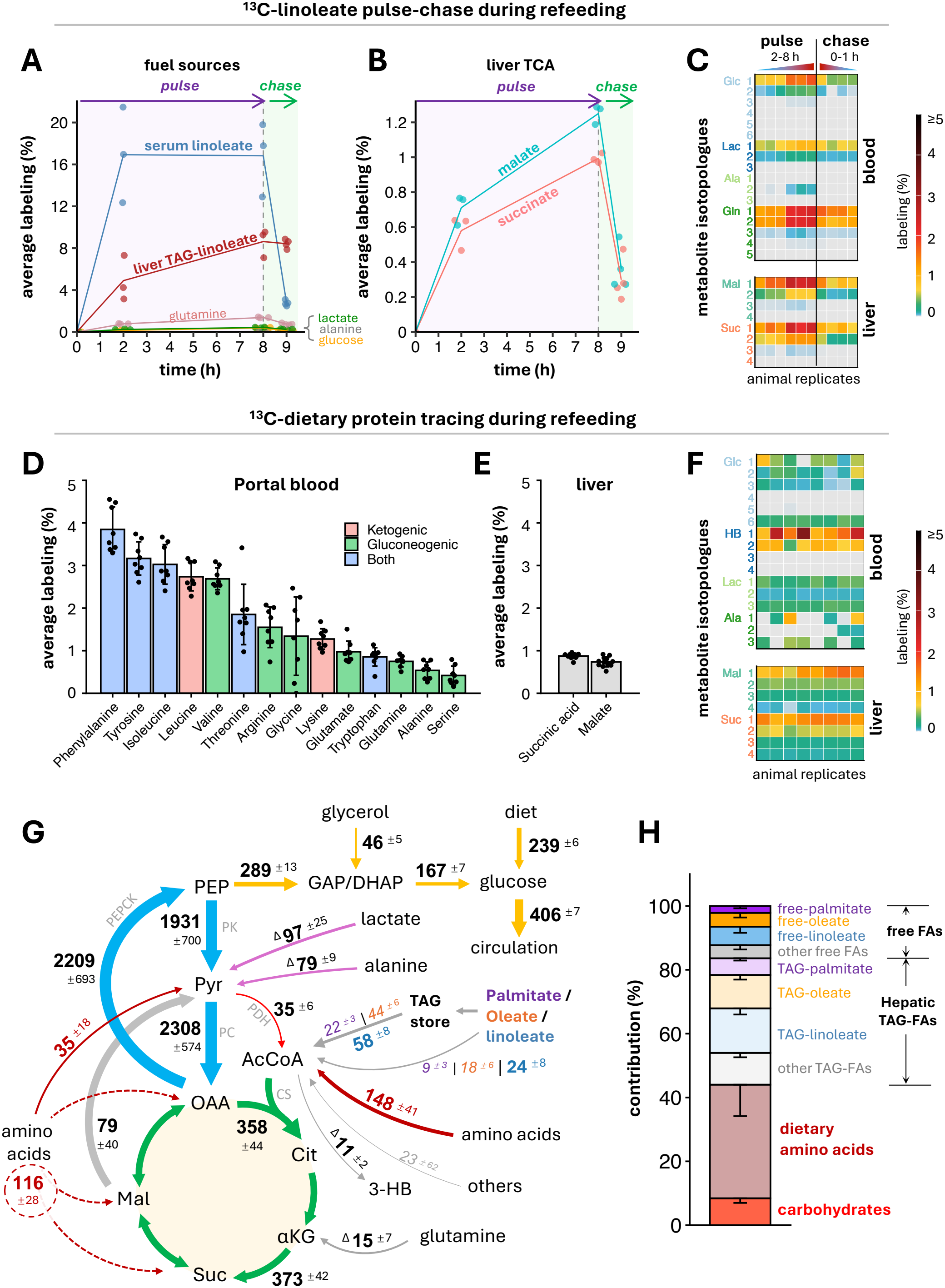
Dietary amino acids and hepatic TAGs are the major fuel source in liver during feeding. (**A-B**) Labeling kinetics in fuel source metabolites (A) and liver TCA cycle intermediates (B) during the U-^13^C-linoleate pulse and chase tracing in the fed state. **(C)** The isotopologue distribution of serum fuel source metabolites and liver TCA cycle intermediates during the U-^13^C-linoleate pulse and chase tracing in the fed state. This data was used for calculating the weighted average carbon labeling data in A-B. Linoleate was either fully labeled or non-labeled and not displayed. (**D-E**) Labeling of portal amino acids (D) and liver TCA cycle intermediates (E) during feeding of diet labeled with ^13^C-proteins. **(F)** Isotopologue distribution of circulating fuel metabolites and liver TCA cycle intermediates during feeding of diet labeled with ^13^C-proteins. Most hepatic amino acids are either fully labeled or non-labeled and thus not displayed. **(G)** Expanded full flux model of hepatic energy metabolism during feeding. Fluxes are in the unit of nmol product molecules / min / g body weight, and shown as center of the 95% confidence interval ± SEM. Interchangeable reactions are presented as net forward reactions and noted with Δ superscript. Refer to Figure 1 captions for abbreviations. **(H)** Sources of acetyl-CoA in the liver during feeding.

### Dietary ketogenic amino acids are a major fuel source for liver during feeding

Besides carbohydrates, circulating free fatty acids and hepatic TAGs, there was still a significant fraction of the hepatic fuels unidentified during feeding (**Figure S4B**). We hypothesized that dietary nutrients could directly supply energy to the liver. As dietary fat accounts for only 10% of the dietary energy, and are processed by the gastrointestinal (GI) tract and absorbed as chylomicrons, which are first delivered to systemic circulation and preferentially cleared by peripheral tissues, we reasoned that dietary fat is less likely to be a major fuel source for the liver. In contrast, dietary protein accounts for approximately 25% of the energy in the chow diet, and amino acids absorbed from the GI tract enters the liver via the portal system and are directly sequestered by the liver before reaching systemic circulation. Therefore, we hypothesized that dietary amino acids could represent an important hepatic fuel during feeding.

To test this hypothesis, in our refeeding procedure, we fed mice with chow containing a small fraction of U-^13^C-labeled protein. Labeling of portal amino acids varied from 1% to 4% (**Figure 4D**), whereas liver malate and succinate were labeled at approximately 1% (**Figure 4E**), indicating substantial metabolism of the dietary amino acids by the hepatic TCA cycle. To robustly quantify the contribution of dietary amino acids as a hepatic fuel source, we incorporated the diverse isotopologue distribution patterns of portal amino acids (mostly fully labeled or non-labeled) and other relevant metabolites observed during ^13^C-protein tracing (**Figure 4F**) and developed a comprehensive MFA full model for the fed state (**Figures 4G**, **S4D**). Details of the computational procedure are provided in the **Supplementary Notes**. Our model showed that acetyl-CoA-producing ketogenic amino acids contributed 36% of hepatic energy production, thus with mostly hepatic TAGs and circulating free fatty acids constituting a near-complete view of hepatic fuel usage in fed mice (**Figure 4H**).

## DISCUSSION

Despite liver’s central role in mammalian metabolism, there surprisingly has been no consensus on its fuel usage to date. To develop a robust and quantitative understanding of the hepatic fuel utilization, we leveraged our comprehensive dataset of ^13^C-tracing of circulating and dietary nutrients, developed a liver-focused whole-body MFA framework, and redefined the liver fuel usage in different nutritional states.

Our model highlights that carbohydrates are a minimal hepatic fuel source during both fasting and feeding, with minor oxidation of pyruvate to acetyl-CoA through PDH. The limited use of glucose and lactate as fuels in the liver is intuitively expected during fasting, when the liver serves as a central hub for glucose production to support peripheral tissues’ energy demand. The persistently limited use of glucose and lactate as fuels during feeding, however, is striking, given the abundant dietary glucose entering the blood circulation. This surprising result is nonetheless consistent with the literature observations that in liver-specific PDH knockout mice, the hepatic acetyl-CoA pool remained unchanged,^35^ and ^14^CO_2_ production from ^14^C-glucose-incubated liver slices collected from 24-h fed mice remained the same as the control.^36^ The distinct nature of hepatic PDH was also evident in a study where the PDH activity in the liver was found barely changed during hyperinsulinemia-euglycemia clamp when glucose becomes the major TCA substrate in the peripheral organs.^37^ How the PDH activity is differentially regulated in the liver and the periphery is a question to be further investigated.

While pyruvate’s entry into the TCA cycle via PDH is limited in both fasted and fed states, its entry through PC is highly active. Both our data and literature support that PC operates at a flux substantially higher than TCA cycle.^16,17,20,30–34^ It is important to note that PC does not render pyruvate as an oxidation substrate, as oxaloacetate produced by PC regenerates itself at the end of each TCA cycle and is not consumed. Instead, PC-generated oxaloacetate supports gluconeogenesis, ureagenesis, redox state, and antioxidant capacity.^38^ In addition, PC, PEPCK and PK forms a futile pyruvate cycle that wastes ATP at a significant rate, and elevation of this futile cycle could be a strategy to increase energy wasting to combat obesity.^39^

With respect to the analysis of PDH versus PC activity in the liver, our work exposed a critical limitation of a methodology widely used in the field. In a representative approach commonly employed in literature, [U-^13^C]pyruvate is used as a tracer to generate [M+3] labeling by PC and [M+2] labeling by PDH in the TCA cycle intermediates, and the [M+3] to [M+2] ratio is used as a proxy for the relative activities of PC and PDH. This approach, however, has a fatal loophole that M+2 labeling can be also readily generated through PC because of the prevalent carbon scrambling generated by the pyruvate cycling and the rapid carbon exchange among oxaloacetate, malate, and the geometrically symmetric fumarate and succinate (**Figure S5**). As a result, this popular approach could significantly overestimate the PDH activity and lead to inaccurate conclusions.

As carbohydrates remained a minimal fuel supply in the liver, β-oxidation provided the vast majority of fuel source during fasting and around half of the fuel (43%-56% by two models of different complexity) during feeding in the liver. In particular, our ^13^C-pulse-chase and MFA modeling identified hepatic TAGs in both fasted and fed states as a sustained fuel source by breaking down into free fatty acids to be oxidized locally in the liver. Meanwhile, this process is closely orchestrated with the TAG synthesis from circulating fatty acids. During fasting, the high incorporation flux of circulating fatty acids into hepatic TAGs leads to an increase in the hepatic TAG content.^40^ During feeding, TAG synthesis from circulating fatty acids (as the dominant source of TAG synthesis, despite elevated de novo lipogenesis ^41–43^) slows down, concurrent with continued TAG oxidation at a significant rate, leading to a reduction in the hepatic TAG content. As such, this hepatic TAG-fatty acid futile cycle and the TAG content is dynamically regulated in response to different nutritional status.

As animals transition to the fed state and total β-oxidation is reduced, dietary amino acids become an important fuel source. Dietary amino acids are delivered to the liver through the portal vein, and many undergo significant first-pass extraction by the liver before reaching the systemic circulation.^44^ Consequently, ^13^C tracing of circulating amino acids would not fully capture this portal influx.^6^ In contrast, direct tracing of proteins from the diet reveals their substantial contribution to hepatic energy metabolism.

Different from ketogenic amino acids, gluconeogenic amino acids are a less efficient fuel source. Those entering the TCA cycle via pyruvate are minor fuels due to the limited flux through PDH. Gluconeogenic amino acids entering the TCA cycle as C_4_ intermediates (oxaloacetate, malate, and succinate) do not provide a net carbon supply for oxidation, despite their substantial entry fluxes, as these C_4_ intermediates are regenerated through the TCA cycle and not consumed. These amino acid-derived anaplerosis instead continues to actively sustains gluconeogenesis during feeding.

## LIMITATIONS OF THE STUDY

Metabolic crosstalk between the liver and peripheral tissues complicates isotope tracer recycling and is an important factor to consider. Our model incorporates a lumped peripheral tissue compartment and captures key crosstalk processes such as the Cori cycle. Future work will incorporate additional organs to provide further metabolic insight and improve accuracy. Second, the liver is spatially and functionally divided into periportal and pericentral zones. Our whole-liver model does not reflect this tissue heterogeneity. Future work integrating imaging mass spectrometry with our pipeline could provide critical insights into hepatic fluxes at fine spatial resolution. In addition, other nutrients such as short chain fatty acids generated from gut microbiota by dietary fiber fermentation may be additional fuels for the liver. Finally, our work covered the fasting and fed states, but other nutritional states, such as under western and ketogenic diet and overfeeding, as well as pathophysiological conditions such as fatty liver disease, remain to be studied.

## ACKNOWLEDGEMENTS

The authors thank all current members and alumni of the Hui lab for their assistance and discussion in the research. We thank Juliya Hsiang and C’Lannye James for mass spectrometry maintenance. This research was supported by the Paul G. Allen Family Foundation 0034665 (S.T.H.), the NIH R00DK117066 (S.T.H.), the NIH R56DK140139 (S.T.H.), and the NIH R56DK148870 (S.T.H.).

## AUTHOR CONTRIBUTIONS

B.Y. and S.T.H. conceived and designed the study. B. Y. conducted experiments and flux analysis. O.T., Y.Y.K. and W.D. contributed to animal surgeries. K.H. contributed to fatty acid tracing. Y.L. developed the mass spectrometry methods. B.Y. and S.T.H. wrote the manuscript. All authors reviewed and contributed feedback to the manuscript.

## DECLARATION OF INTERESTS

The authors declare no competing interests.

## STAR METHODS

## KEY RESOURCES TABLE

| **REAGENT or RESOURCE** | **SOURCE** | **IDENTIFIER** |
|---|---|---|
| ***Chemicals, Peptides, and Recombinant Proteins*** |  |  |
| linoleic acid (<sup>13</sup>C<sub>18</sub>, 99%) | Sigma-Aldrich | 605735-100MG |
| bovine serum albumin, fatty acid free, ≥96% | Sigma-Aldrich | A6003 |
| Potassium hydroxide, semiconductor grade, 99.99% | Sigma-Aldrich | 306568-100G |
| Algal crude protein extract (<sup>13</sup>C 98%) | Sigma-Aldrich | 642878-1G |
| ***Experimental Models: Organisms/Strains*** |  |  |
| Mouse: C57BL/6J | Jackson laboratory | 000664 |
| ***Software and Algorithms*** |  |  |
| El-MAVEN software | Elucidata https://docs.polly.elucidata.io/index.html |  |
| RStudio | Posit https://posit.co/download/rstudio-desktop/ |  |
| AccuCor | Github: https://github.com/XiaoyangSu/AccuCor |  |
| ***Others*** |  |  |
| chow diet | PicoLab Mouse Diet 20 | 5058 |
| XBridge BEH Amide XP column | Waters | 176002889 |
| Acquity UPLC BEH C18 column | Waters | 186003719 |
| catheter for mouse jugular vein | Instech Laboratories | C20PUMJV1301 |
| vascular access button, 1 channel | Instech Laboratories | VABM1B/25 |
| tether for 1 channel button | Instech Laboratories | VABM1T/25 |
| Buprenorphine base ER 0.5 mg/mL | Wedgewood | Rx # 7270862 |
| Swivel | Instech Laboratories | 375/25PS |
| counter balanced arm | Instech Laboratories | SMCLA |
| Blood collection Microvette | Starstedt Inc | 16.440.100 |
| Heparin sodium 5000 U/mL | McKesson Corp. | - |

## RESOURCE AVAILABILITY

## Lead Contact

Additional information and requests for resources should be directed to the Lead Contact, Sheng Tony Hui.

## Materials AVAILABILITY

No new reagents were generated in this study.

## Data and Code Availability

A complete suite of data and R script is accessible at https://github.com/yuanboFaith/liver_MFA

## EXPERIMENTAL MODEL AND SUBJECT DETAILS

All mouse work followed protocols approved by the Institutional Animal Care and Use Committee of Harvard Medical Area. C57BL/6J mice were housed on a normal light cycle (7 AM to 7 PM), and were 9-14 weeks old (25-30 g) when used in experiment. The animals were fed with standard chow (PicoLab Mouse Diet 5053). For *in vivo* tracer infusion, a jugular vein catheter was inserted into the right jugular vein, under aseptic conditions and anesthesia induced by isoflurane. The catheter was tunneled subcutaneously to the back of the interscapular area, and connected to a single-channel vascular access button. The catheter patency was maintained by sealing with lock solution composed of 50% glycerol in saline, with 200 U heparin/mL. After surgery, 50 µL of 0.5 mg/mL analgesic buprenorphine (extended release) per 25 g body weight was subcutaneously injected to the right flank. The animal was allowed to recover from surgery for at least five days before use in experiment.

## METHOD DETAILS

### Pulse-chase tracing with ^13^C-linoleate

200 mg U-^13^C linoleic acid (Sigma 605735) and 300 mg BSA (Sigma A6003) were added to neutralizing potassium hydroxide (KOH) (Sigma 306568) saline solution, vigorously sonicated for hours, pH adjusted to 8.5 by KOH, to finally yield a clear 18.6 mL solution of 36 mM potassium linoleate.

For the pulse experiment during fasting, the mouse was transferred to a new cage without food at 9 am, and the ^13^C-linoleate tracer was infused to conscious and freely moving animal at 3 µL/min. The animals were infused for different durations ranging from 2 - 12 hours before sacrifice by cervical dislocation. 40 µL blood was collected via tail snip and transferred into a Microvette tube with clotting activator (Starstedt, 16.440.100), and was kept on ice during collection. The blood was centrifuged at 5,000 ×g for 10 min. 4 µL serum was aliquoted in separate tubes, and stored at −80°C. Liver and other tissues were harvested and snap frozen by liquid nitrogen-cooled Wollenberger clamps, and stored in −80°C. For the chase experiment, after an 8-hour infusion, the infusion was terminated, and the sample was collected at different time points in the following 2 hours.

For tracing during the fed state, the mice were fasted during the daytime (9 am to 7 pm), and was allowed to get access to food ad libitum at 7 pm concurrent with the start of the infusion with ^13^C-linoleate using the procedure mentioned above.

### Tracing with ^13^C-protein in the diet

A total of 18.2 g of chow was ground into a fine powder using an electric coffee grinder and mixed with 0.7 g of ^13^C-labeled algal protein powder in the grinder. 10 mL water was then added, and the mixture was manually kneaded into a paste. Animals were fasted from 9:00 a.m. to 7:00 p.m. and then fed the labeled paste for 3 h before sacrifice. Following cervical dislocation, the portal vein was cut, and portal blood was aspirated using a pipette and collected, and liver was harvested as described above.

### Serum and tissue sample preparation for LC-MS analysis

To measure ^13^C-labeling in circulating metabolites, 4 µL serum was mixed with 60 µL of −20°C extraction solvent of methanol: acetonitrile: water at 40: 40: 20 volume ratio. The sample was vigorously vortexed, and centrifuged at 4°C at 13,000 g for 10 min. 30 µL supernatant was transferred to the LC vial with cone insert, and 5 µL was injected to the LC-MS. To measure ^13^C-labeling in liver TCA metabolites, the frozen liver was first pulverized into a fine powder using a CryoMill under liquid nitrogen, and then 25 mg tissue was extracted with 1 mL extraction solvent, and processed in like manner as the serum.

To measure hepatic TAG-linoleate labeling, 25 mg liver powder was mixed with 0.6 mL 50% methanol containing 50 mM KOH (to remove free fatty acids) and 1 mL hexane (to extract TAG) in 2 mL tube, and homogenized with stainless steel ball (Grainger 4RJH8) for 20 seconds by CryoMill under room temperature. The sample was centrifuged at 10,000 g for 5 min. 0.7 mL of the hexane supernatant was transferred to a 2 mL tube and SpeedVac dried at 40°C for 30 min. The dried TAG residue was then saponified into free fatty acids using 0.7 mL of 0.3 M KOH in methanol at 60° for 90 min. The solution was neutralized with 8 µL formic acid. The sample was then centrifuged at 17,000 g for 10 min, and the supernatant was transferred to an LC-MS vial for analysis.

### Metabolites ^13^C-labeling analysis with LC-MS

For serum and tissue metabolites analysis, chromatographic separation was achieved using Vanquish UHPLC (Thermo Scientific, Waltham, MA, USA) and XBridge BEH Amide XP column (2.5 µm, 2.1 mm × 150 mm) with guard column (2.5 µm, 2.1 mm × 5 mm) (Waters, Milford, MA). The mobile phase A was water: acetonitrile 95:5, and mobile phase B was water: acetonitrile 20:80, with both phases containing 10 mM ammonium acetate and 10 mM ammonium hydroxide. The elution linear gradient was: 0 ∼ 3 min, 100% B; 3.2 ∼ 6.2 min, 90% B; 6.5 ∼ 10.5 min, 80% B; 10.7 ∼ 13.5 min, 70% B; 13.7 ∼ 16 min, 45% B; and 16.5 ∼ 22 min, 100% B, with flow rate of 0.3 mL/min. The autosampler was at 4°C. The injection volume was 5 µL. Needle wash was applied between samples using methanol: acetonitrile: water at 40: 40: 20. The mass spectrometry used was Q Exactive HF (Thermo Fisher Scientific, San Jose, CA), and scanned from 70 to 1000 **m/z** with switching polarity. The resolution was 120,000. Metabolites were identified based on accurate mass and retention time using an in-house library, and the isotopic labeling was analyzed by EI-Maven. ^13^C-natural abundance was corrected in R using package AccuCor. ^45^

### Metabolic flux analysis (MFA)

MFA is an established framework for inferring metabolic fluxes from isotope labeling data, most commonly ^13^C-labeling data generated by mass spectrometry. With MFA, we determined metabolic fluxes on the networks we constructed by searching for the set of flux values that correspond to labeling patterns closest to the measured labeling patterns across multiple ¹³C-tracing experiments. In brief, we used the known biochemical reactions and the fate of carbon atoms in those reactions to simulate metabolite isotopologue distributions for a given metabolic network and an initial set of randomly determined flux values for reactions on the network. We compared the simulated isotopologue distributions with the measurements and estimated how small changes in the fluxes would affect the simulated labeling. These estimates guided how much to increase or decrease each flux to improve agreement between simulated and measured isotopologue distributions. We repeated this process and reached the set of fluxes that gave the smallest overall difference between simulated and measured labeling. This set of fluxes was then taken as the determined fluxes from MFA.

To implement the procedure of simulating metabolite isotope labeling from fluxes, the metabolic network was first coded into a stoichiometric matrix **S**, and decomposed into subnetworks of elementary metabolite units (EMUs).^29,46^ Under the steady-state mass-balance constraint **S· v = 0**, a set of free fluxes **u** was identified, and the full flux vector **v** was represented as ***v*= N · *u***, where the columns of **N** form a basis for the null space of **S**. The free fluxes **u** were initialized with random values subject to the flux-positivity constraints. For each tracer **k**, these initial fluxes were used to calculate the simulated labeling vector *l^(k)^_sim_* which was then compared to the measured labeling.

The next step was to adjust the initial fluxes to improve the fit. We followed the established procedure in the MFA framework for making the flux adjustment. Briefly, we calculated a sensitivity matrix **D^(k)^** for each ^13^C-tracer **k**. Its entries are the partial derivatives of the simulated isotopologue fractions with respect to the free fluxes. Each column corresponded to a free flux, and each row corresponded to an isotopologue fraction for a given metabolite, tissue compartment, and animal. Sensitivity matrices from different tracer experiments were stacked to form **D**, and the simulated and observed labeling vectors were combined in the same order to form ***l***_sim_ and ***l***_obs_, respectively. The free fluxes were then updated as ***u***← ***u* + Δ*u***, where **Δ*u*** was obtained by solving the quadratic programming problem **min**_Δ_*_u_ Φ* **= 2 · *J^T^* · Δu + Δ*u^T^* ·H · Δ*u***, with ***J*= D*^T^* · (*l****_sim_* **-*l****_obs_* ) and **H= D^T^ · D**, subject to **N· (u + Δu)≥ 0**.^46^ The inequality ensured that all reaction fluxes remained nonnegative after each update. Total whole-body CO₂ production was constrained to 1800 nmol/min/g body weight during fasting and 2160 nmol/min/g body weight during feeding.^6,26^

Following each flux update, the simulated labeling and sensitivity matrix were recalculated. Iteration continued until the relative standard deviation of the cost values from the seven most recent iterations was below 0.1%, or until a maximum of 25 iterations was reached, whichever occurred first. To reduce the likelihood of convergence to a local minimum, the MFA procedure was repeated from at least 15 independently generated initial flux sets, and the solution with the lowest residual sum-of-squares cost was selected. Details of the MFA procedure are provided in **Supplementary Notes A and B**.

MFA calculations were performed on a workstation equipped with an Intel Core i9-13900K processor, 32 logical processors, and 128 GB of RAM. Computation was performed in R, and package **parallel** was used for parallel computation. For the fasted-state base model, each iteration required approximately 3 s and each complete MFA run required 1–2 min. For the full fed-state model (with highest complexity in the modeled network), each iteration required approximately 14 s and each MFA run required 3–6 min.

## Notes

### Competing Interest Statement

The authors have declared no competing interest.

