## Supplemental Figures for "Comprehensive Quantification of Hepatic Fuel Usage with *in vivo* ^13^C Metabolic Flux Analysis"

**with *in vivo* ^13^C Metabolic Flux Analysis**

* Correspondence: shui@hsph.harvard.edu (S.T.H.)

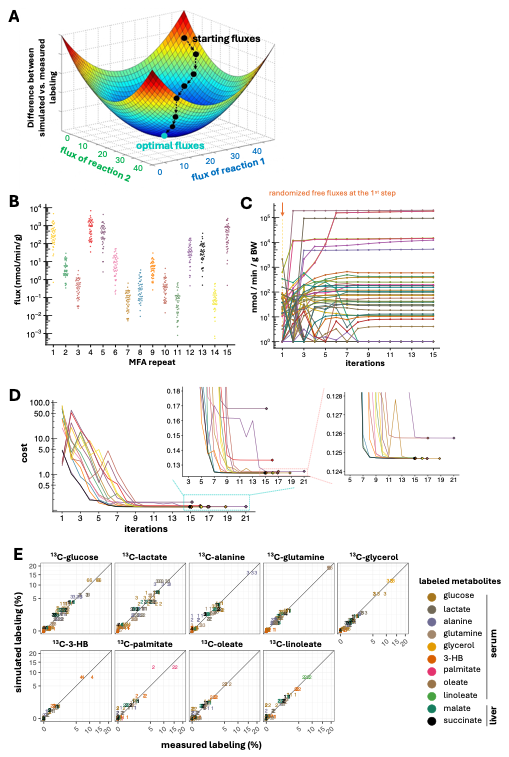

**Figure S1. In vivo ^13^C metabolic flux analysis (MFA) of hepatic energy metabolism in fasting.** Related to Figure 1.

(A) **Optimization of metabolic fluxes. Starting from randomly initialized values, fluxes are iteratively updated to minimize the discrepancy between simulated and measured isotopologue distributions. The arrows illustrate the sequence of updates of the fluxes toward a minimum of this discrepancy.**
(B) Values of the free fluxes that are initiated with random values at the start of the MFA procedure. The MFA procedure was repeated for a total of 15 times, each initiated with a random set of fluxes. Dependent fluxes are calculated from free fluxes based on stoichiometric mass balance.
(C) Convergence of the free fluxes in a single MFA procedure.
(D) Convergence of the cost functions from the 15 MFA procedure repeats. Each MFA repeat is presented as a trace. For each repeat, the iteration is terminated when reaching a maximum of 25 steps, or when the cost of the seven most recent consecutive iterations has barely changed (with a relative error of less than 0.1%), whichever comes first. The termination step is noted with a diamond. Fluxes that give the lowest cost are selected as the optimal fit.
(E) Comparison of the simulated metabolite isotopologue labeling against measured labeling under the infusion of different ^13^C-tracers. Each color-coated number indicate the number of ^13^C atoms in an isotopologue (e.g., 3 indicates M+3) from an animal replicate.

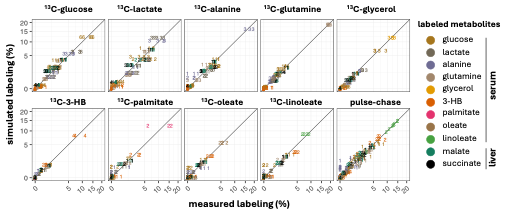

**Figure S2. Comparison of the simulated metabolite isotopologue labeling against measured labeling under the infusion of different ^13^C-tracers.** Related to Figure 2.

Each color-coated number in the plots indicate the number of ^13^C atoms in an isotopologue (e.g., 3 indicates M+3) from an animal replicate. Compared to Figure S1E, data from the pulse-chase tracing is also included to recreate the expanded MFA model during fasting.

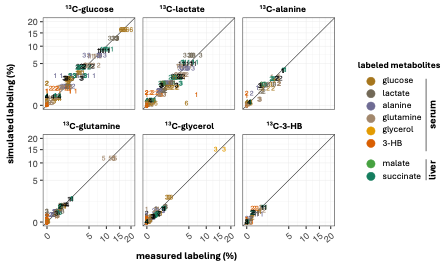

**Figure S3. Comparison of the simulated metabolite isotopologue labeling against measured labeling under the infusion of different ^13^C-tracers in the fed state.** Related to Figure 3.

The simulated data is created from the base model for the fed state. Each color-coated number in the plots indicate the number of ^13^C atoms in an isotopologue (e.g., 3 indicates M+3) from an animal replicate.

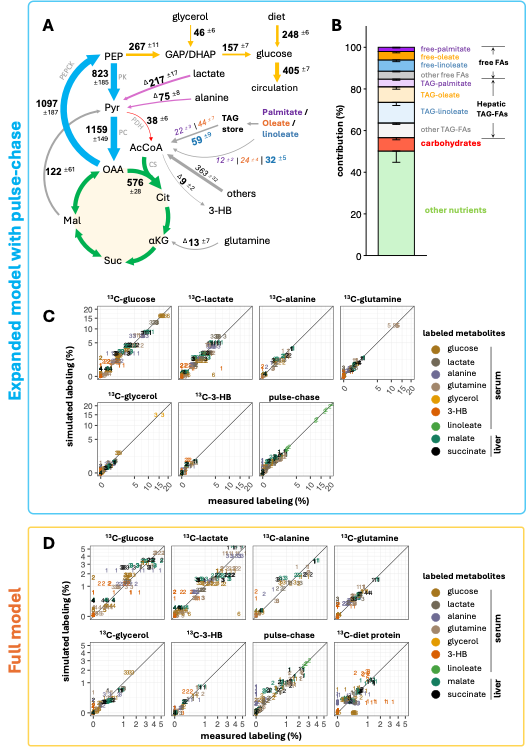

**Figure S4. Dietary amino acids and hepatic intracellular triacylglycerols are the major fuel source in liver during feeding.** Related to Figure 4.

(A) A liver energy metabolism flux model. It is expanded from the base model in Figure 3B by incorporating the ^13^C-linoleate pulse-chase data. Fluxes are in units of nmol product molecules / min / g body weight, and shown as center of the 95% confidence interval ± SEM. Interchangeable reactions are presented as net forward reactions and noted with Δ superscript. Abbreviations refer to Figure 1F.
(B) Sources of acetyl-CoA in liver during feeding (summary of Figure S3A). In addition to hepatic TAG as a main fuel source and free fatty acids and carbohydrate as a minor source, a significant fraction of fuel source remained unidentified.
(C) Comparison of the simulated metabolite isotopologue labeling against measured labeling based on model in panel A.
(D) Comparison of the simulated metabolite isotopologue labeling against measured labeling based on the full red model in Figure 4G. Considering the small labeling values from the pulse-chase and ^13^C-protein tracing experiment , a zoom-in 0-5% labeling range was used in this plot.

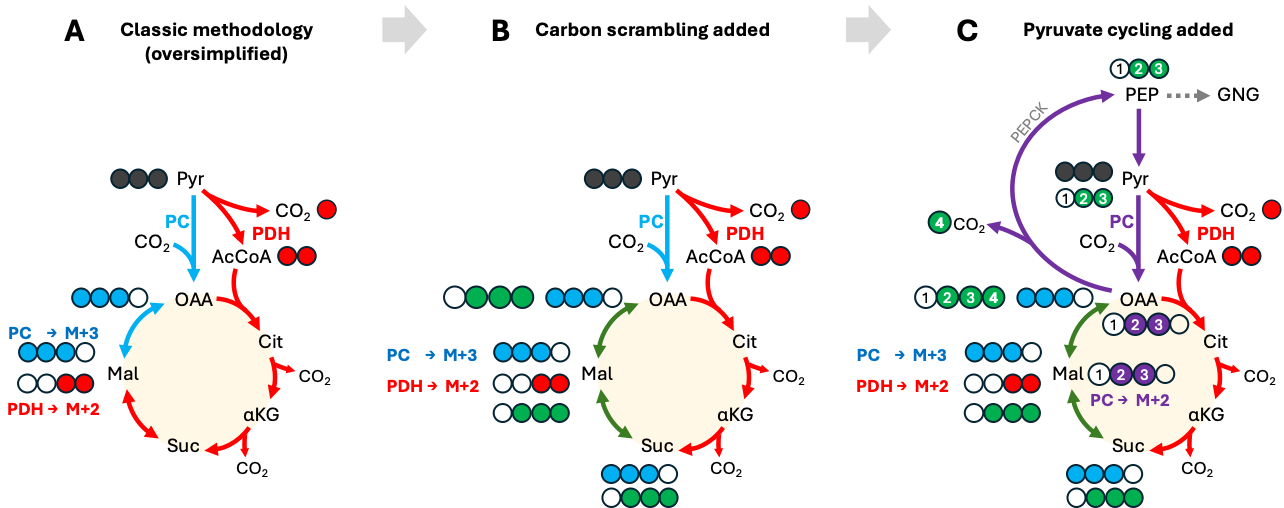

**Figure S5. A common pitfall in estimating relative pyruvate dehydrogenase (PDH) and pyruvate carboxylase (PC) activities from simple isotopologue ratios.**
**(A)** A representative method commonly used in the field. Entry of [U-^13^C]-pyruvate through PDH produces M+2 acetyl-CoA and subsequently M+2 TCA cycle intermediates, whereas entry through pyruvate carboxylase (PC) produces M+3 TCA cycle intermediates. Under this simplified model, the M+3-to-M+2 ratio is commonly used as a proxy for the relative activities of PC and PDH.

**(B)** The above interpretation does not account for carbon scrambling within the TCA cycle. M+3 oxaloacetate-derived intermediates can equilibrate through the symmetric succinate/fumarate segment of the cycle, resulting in redistribution of the ^13^C labels and the formation of positionally distinct M+3 isotopomers.

**(C)** Following this scrambling, decarboxylation of OAA through phosphoenolpyruvate carboxykinase (PEPCK) can remove either a labeled or an unlabeled carbon, producing M+2 phosphoenolpyruvate (PEP) and subsequently M+2 pyruvate through pyruvate cycling. Re-entry of this M+2 pyruvate through PC can therefore generate M+2 TCA cycle intermediates. Thus, PC-dependent metabolism can produce both M+3 and M+2 isotopologues, complicating the attribution of M+2 labeling exclusively to PDH and limiting the use of the M+3-to-M+2 ratio as a direct measure of relative PC and PDH activities.
