## Supplemental Notes for "Comprehensive Quantification of Hepatic Fuel Usage with *in vivo* ^13^C Metabolic Flux Analysis"

**Supplementary Note A**

**Algorithm of metabolic flux analysis (MFA):**

**the Elementary Metabolite Unit (EMU) implementation**

***A.1. Determine the optimal fit of Metabolic Fluxes***

The EMU approach, first established by Antoniewicz *et al*., has become a popular MFA implementation to determine metabolic fluxes from isotopologue distribution data.^1,2^ Below is a detailed documentation of this procedure adapted to our current work, in particular in view of the integration of different ^13^C-tracing experiments.

1. Construct the stoichiometric matrix $\mathbf{S}$ of the metabolic network. $\mathbf{S}$ is a $m\times k$ matrix, with rows corresponding to $m$ metabolites, and columns corresponding to $k$ fluxes, with $m<k$, $r$ = rank($\mathbf{S}$) = $m$*.*
2. Express all fluxes $\boldsymbol{v}$ as a linear function of the free fluxes $\boldsymbol{u}$ (which are independent from each other). The number of free fluxes $p$ equals $k-m$. A set of indices of independent columns that correspond to the free fluxes can be acquired with QR decomposition of $\mathbf{S}$. The columns of $\mathbf{S}$ can be rearranged to create two blocks, an $m\times p$ matrix $\mathbf{S}_{\mathbf{u}}$ with columns corresponding to the free fluxes $\boldsymbol{u}$, and an $m\times m$ matrix $\mathbf{S}_{\mathbf{2}}$ with columns corresponding to the dependent fluxes $\boldsymbol{v}_{\mathbf{2}}$, such that $\boldsymbol{S\cdot}\boldsymbol{v}\mathbf{=}\left[ \mathbf{S}_{\mathbf{u}}\mathbf{|}\mathbf{S}_{\mathbf{2}} \right]\left[ \begin{matrix} \boldsymbol{u} \\ \boldsymbol{v}_{\mathbf{2}} \end{matrix} \right]\mathbf{=}\mathbf{S}_{\mathbf{u}}\mathbf{}\boldsymbol{\cdot}\boldsymbol{u}\mathbf{+}\mathbf{S}_{\mathbf{2}}\boldsymbol{\cdot}\boldsymbol{v}_{\mathbf{2}}\mathbf{=0}$. The dependent fluxes can be expressed as a function of the free fluxes as $\boldsymbol{v}_{\mathbf{2}}\mathbf{=-}{\mathbf{S}_{\mathbf{2}}^{\mathbf{-1}}\boldsymbol{\cdot S}}_{\mathbf{u}}\boldsymbol{\cdot}\boldsymbol{u}$. The full flux set $\boldsymbol{v}$, including both free and dependent fluxes, can be expressed as $\boldsymbol{v}\boldsymbol{=N\cdot}\boldsymbol{u}$, with $\mathbf{N=}\left[ \begin{matrix} \mathrm{diag}\left( 1 \right)_{(p\times p)} \\ \mathbf{-}{\mathbf{S}_{\mathbf{2}}^{\mathbf{-1}}\boldsymbol{\cdot S}}_{\mathbf{u}} \end{matrix} \right]$. Note that the calculated fluxes are in the order of columns in $\mathbf{S}_{\mathbf{u}}\mathbf{}$ and $\mathbf{S}_{\mathbf{2}}$. Here $\mathbf{N}$ is a null space of $\mathbf{S}$, with $\mathbf{S}\boldsymbol{\cdot}\mathbf{N=0}$ .

As an example, consider the simple TCA cycle below where at steady state all five reaction fluxes are equal. One of the five metabolite balance equations is redundant and gives a 5$\times$4 dependent flux block $\mathbf{S}_{\mathbf{2}}$, which has no ordinary inverse. Therefore, we compute the dependent fluxes $\boldsymbol{v}_{\mathbf{2}}\mathbf{=-}{\mathbf{S}_{\mathbf{2}}^{+}\boldsymbol{\cdot S}}_{\mathbf{u}}\boldsymbol{\cdot}\boldsymbol{u}$ for all networks, where $\mathbf{S}_{\mathbf{2}}^{+}$ denotes the Moore-Penrose pseudoinverse of $\mathbf{S}_{\mathbf{2}}$. When $\mathbf{S}_{\mathbf{2}}$ is square and invertible, its pseudoinverse equals its ordinary inverse.

| **flux** | **reaction** | **Carton atom transition** |
| --- | --- | --- |
| $v_{1}$ | Pyr -> AcCoA + CO_2_ | abc -> bc + a |
| $v_{2}$ | AcCoA + OAA -> Cit | abcd + ef -> dcbfea |
| $v_{3}$ | Cit -> α-KG + CO_2_ | abcdef -> abcde + f |
| $v_{4}$ | αKG -> Suc + CO_2_ | abcde -> bcde + a |
| $v_{5}$ | Suc -> OAA | abcd -> abcd |

3. For each ^13^C-tracer (e.g., U-^13^C glucose) infusion experiment $k$:
   a. Perform EMU decomposition of the metabolic network. Briefly, start with the metabolites or fragments of metabolites whose isotopologue distributions are to be simulated. Use reaction atom mappings to trace each EMU (a defined subset of a metabolite’s carbon atoms) backward through the network until reaching a substrate with specified labeling or a previously identified EMU. Group the resulting EMU reactions by EMU size and connectivity for isotope balance calculations.
   b. Construct the mass balance equations $\mathbf{A}_{i}\mathbf{X}_{i}\mathbf{=}\mathbf{B}_{i}\mathbf{Y}_{i}$ for each subnetwork of EMU size of $i$:

- The matrix $\mathbf{A}_{i}$ accounts for the production and consumption of EMUs, and $\boldsymbol{B}_{i}$ accounts for contributions from its inputs. The entries of $\mathbf{A}_{i}$ and $\mathbf{B}_{i}$ are linear combinations of the reaction fluxes , which are expressed in terms of the free fluxes $\boldsymbol{u}$.
- Each row of $\mathbf{X}_{i}$ contains the unknown isotopologue distribution of an EMU of size $i$. Each row of $\mathbf{Y}_{i}$ contains a distribution that is known when solving the subnetwork. This distribution comes either from the measured labeling of a substrate EMU of size $i$ or from the convolution (Cauchy product) of the isotopologue distributions of two smaller EMUs whose sizes sum to $i$. In both matrices and their derivatives with respect to the free flux $u_{j}$, the columns correspond to isotopologues with 0 to $i$ ¹³C atoms (M+0 through M+$i$).
  c. Loop through each sub-network to calculate $\frac{d\mathbf{A}_{i}}{du_{j}}$ and $\frac{d\mathbf{B}_{i}}{du_{j}}$ , which are constants for any given metabolic network (independent of tracing experiment and the optimization iteration).

***Enter the optimization iterations.*** Each iteration concludes with an updated set of free fluxes, which leads to an update of the simulated labeling in the following iteration. In each iteration, $\mathbf{A}_{i}\mathbf{X}_{i}\mathbf{=}\mathbf{B}_{i}\mathbf{Y}_{i}$ and the associated derivatives are solved sequentially from small to big EMU sizes.

4. Initiate random free fluxes $\boldsymbol{u}_{0}$, *s.t.* the entire flux set $\boldsymbol{v}_{0}\boldsymbol{\geq0}$.
5. Loop through each ^13^C-tracer infusion experiment $k$. In the experiment $k$:
   a. Loop through decomposed sub-networks sequentially from small to big EMU sizes. In sub-network with EMU of size $i$:
      i. Calculate matrices $\mathbf{A}_{i}$ and $\mathbf{B}_{i}$ by plugging in the initial flux values $\boldsymbol{u}_{0}$.
      ii. Calculate $\mathbf{Y}_{i}$. For the starting sub-network, $\mathbf{Y}_{1}$ corresponds to external substrates (e.g., unlabeled sources of glycogen, triglyceride, etc., and infused ^13^C-tracer) that feeds into the sub-network with known IDV; for EMU of bigger sizes, $\mathbf{Y}_{i}$ is calculated from substrates and $\mathbf{X}$ of smaller EMUs, i.e., rows of $\mathbf{Y}_{i}$ may be directly copied from substrates’ labeling or rows of $\mathbf{X}$ of smaller sizes, or as their Cauchy product.
      iii. Calculate ${\mathbf{X}_{i}\mathbf{=A}}^{-1}\mathbf{BY}$. Keep a systematic record of the newly calculated EMUs (i.e., rows of $\mathbf{X}_{i}$). The library of these EMUs will be needed to calculate $\mathbf{Y}_{i}$ and $\frac{d\mathbf{Y}_{i}}{du_{j}}$ later.
      iv. Calculate derivatives, looping through each free flux $u_{j}$.

Calculate $\mathbf{Y}$ derivatives $\frac{d\mathbf{Y}_{i}}{du_{j}}$ . As $\mathbf{Y}_{1}$ corresponds to substrates, $\frac{d\mathbf{Y}_{1}}{du_{j}}$ is a matrix of zeros, independent of fluxes; otherwise $\frac{d\mathbf{Y}_{i}}{du_{j}} (i\geq2)$ is calculated from $\mathbf{X}$ and d$\mathbf{X}$ of smaller EMUs.

Calculate $\frac{d\mathbf{X}_{i}}{du_{j}}=\mathbf{A}_{i}^{-1}(\frac{d\mathbf{B}_{i}}{du_{j}}\mathbf{Y}_{i}+\frac{d\mathbf{Y}_{i}}{{du}_{j}}\mathbf{B}_{i}-\frac{d\mathbf{A}_{i}}{du_{j}}\mathbf{X}_{i})$. Keep a systematic record of $\frac{d\mathbf{X}_{i}}{du_{j}}$. The information will be used to calculate the derivatives of $\mathbf{Y}$ of bigger EMU sizes.

v. Conclude the loop through all free fluxes. Continue to the next EMU size $i+1$.
b. Prepare the sensitivity matrix $\mathbf{D}^{(k)}$ of metabolites in circulation and tissues by compiling the corresponding EMU (row) in $\frac{d\mathbf{X}}{du_{j}}$ across all free fluxes, and transpose rows to columns. In $\mathbf{D}^{(k)}$, each row corresponds to a metabolite’s isotopologue, and each column corresponds to a free flux. As such, we have

| $\mathbf{D}^{(k)}\boldsymbol{=}\left[ \begin{matrix} \frac{{\partial\boldsymbol{l}}_{glc\_sim}^{(k)}}{\partial u_{1}} & \boldsymbol{\ldots} & \frac{{\partial\boldsymbol{l}}_{glc\_sim}^{(k)}}{\partial u_{k-m}} \\ \frac{{\partial\boldsymbol{l}}_{lac\_sim}^{(k)}}{\partial u_{1}} & \boldsymbol{\ldots} & \frac{{\partial\boldsymbol{l}}_{lac\_sim}^{(k)}}{\partial u_{k-m}} \\ \boldsymbol{\vdots} & \boldsymbol{\ddots} & \boldsymbol{\vdots} \\ \frac{{\partial\boldsymbol{l}}_{gln\_sim}^{(k)}}{\partial u_{1}} & \boldsymbol{\ldots} & \frac{{\partial\boldsymbol{l}}_{gln\_sim}^{(k)}}{\partial u_{1}} \end{matrix} \right]$ | with $\boldsymbol{l}_{glc\_sim}^{(k)}\boldsymbol{=}\left[ l_{0}, l_{1}\ldots l_{6} \right]^{T}$  and $\frac{{\partial\boldsymbol{l}}_{glc\_sim}^{(k)}}{\partial u_{j}}\boldsymbol{=}\left[ \frac{{\partial l}_{0}}{\partial u_{j}}\boldsymbol{,}\frac{{\partial l}_{1}}{\partial u_{j}}\boldsymbol{\ldots}\frac{\partial l_{6}}{\partial u_{j}} \right]^{T}$ |
| --- | --- |

Here $\boldsymbol{l}_{glc\_sim}^{(k)}$, $\boldsymbol{l}_{lac\_sim}^{(k)}$ , $\boldsymbol{l}_{gln\_sim}^{(k)}$ is the simulated isotopologue distribution vector (IDV) of glucose, lactate, and glutamine, respectively, and $\frac{{\partial\boldsymbol{l}}_{glc\_sim}^{(k)}}{\partial u_{j}}$, $\frac{{\partial\boldsymbol{l}}_{lac\_sim}^{(k)}}{\partial u_{j}}$, and $\frac{{\partial\boldsymbol{l}}_{gln\_sim}^{(k)}}{\partial u_{j}}$ the corresponding IDV derivatives with respect to free flux $u_{j}$, during the infusion of the given ^13^C-tracer$k$. In the illustrated $\mathbf{D}^{(k)}$, the first, second, and last row represents a *7* *× p, 4 × p,* and *6 × p* IDV derivative matrix block of glucose, lactate, and glutamine, respectively. We include $\boldsymbol{l}_{glycerol\_sim}^{(k)}$ in the analysis only when $k$ = ^13^C-glycerol, and leave it out during the infusion of other tracers where glycerol is barely labeled. For later discussion convenience, we use $\boldsymbol{l}_{sim}^{(k)}$ to denote the sequential combination of $\boldsymbol{l}_{glc\_sim}^{(k)}$, $\boldsymbol{l}_{lac\_sim}^{(k)}$ … $\boldsymbol{l}_{gln\_sim}^{(k)}$ into a single vector, i.e., ${\boldsymbol{l}^{T}}_{sim}^{(k)}=[{\boldsymbol{l}^{T}}_{glc_{sim}}^{\left( k \right)} \boldsymbol{l}_{lac\_sim}^{T(k)} \ldots{\boldsymbol{l}^{T}}_{gln\_sim}^{(k)} ]$.

c. Conclude the analysis of experiment $k$. Repeat the procedure for experiment $k+1$.

6. Now conclude the analysis of all different tracing experiments. Calculate the objective value (cost) $\Phi=\left( \boldsymbol{l}_{sim}\boldsymbol{-}\boldsymbol{l}_{obs} \right)^{T}\boldsymbol{\cdot}\left( \boldsymbol{l}_{sim}\boldsymbol{-}\boldsymbol{l}_{obs} \right)$, where $\boldsymbol{l}_{sim}$ is the simulated labeling vector containing the sequential combination of $\boldsymbol{l}_{sim}^{(k)}$ across differential tracing experiments, and $\boldsymbol{l}_{obs}$ the experimentally observed labeling counterpart.
7. Stack sensitive matrices $\mathbf{D}^{(k)}$ from different ^13^C-tracing experiments into a single matrix, with

$$\mathbf{D}\boldsymbol{=}\left[ \begin{matrix} \mathbf{D}^{(glc)} \\ \boldsymbol{\vdots} \\ \mathbf{D}^{(\mathrm{CO}_{2})} \end{matrix} \right]$$

with the superscript indicating the ^13^C-tracer used in the experiment where the sensitive matrix is derived from.

8. Proceed to quadratic programming (QP) problem to calculate $\Delta\boldsymbol{u}$ :

$$\min_{\Delta\boldsymbol{u}} \Phi=2\boldsymbol{\cdot}\boldsymbol{J}^{T}\boldsymbol{\cdot}\Delta\boldsymbol{u}\boldsymbol{+}\Delta\boldsymbol{u}^{T}\boldsymbol{\cdot}\mathbf{H}\boldsymbol{\cdot}\Delta\boldsymbol{u}$$

$\mathrm{with}$ $\boldsymbol{J=}\mathbf{D}^{T}\boldsymbol{\cdot(}\boldsymbol{l}_{sim}\boldsymbol{-}\boldsymbol{l}_{obs}\boldsymbol{)}$ and $\mathbf{H}\boldsymbol{=}\mathbf{D}^{T}\boldsymbol{\cdot}\mathbf{D}$

$$s.t. \mathbf{N}\boldsymbol{\cdot}\boldsymbol{(u}_{\boldsymbol{0}}\boldsymbol{+}\Delta\boldsymbol{u}\boldsymbol{)\geq0}$$

The QP is solved using *solve.QP* function from *quadprog* package. To ensure that $\mathbf{H}$ is computationally positive definite, a tolerance $tol$ is calculated from $\mathbf{H}$’s eigenvalues λ and the machine’s double-precision epsilon $\varepsilon$

$$tol=max( max(\lambda) \times\varepsilon, \varepsilon)\times100$$

Eigenvalues smaller than $tol$ is substituted by $tol$, and then $\mathbf{H}$ is reconstructed with spectral decomposition $\mathbf{H=V}\boldsymbol{\Lambda}\mathbf{V}^{\mathbf{T}}$, where $\mathbf{V}$ is the eigenvector matrix, and $\boldsymbol{\Lambda}$ the diagonal matrix of the now updated eigenvalues. Note that $tol$ may be empirically adjusted. Alternatively, the tolerance value may be added directly to the diagonal elements of $\mathbf{H}$.

9. Update $\boldsymbol{u=}\boldsymbol{u}_{\boldsymbol{0}}\boldsymbol{+}\Delta\boldsymbol{u}.$
10. Repeat the procedure from step #5 to #9 using the now updated $\boldsymbol{u}$. The EMU labeling and the associated derivatives are updated at each iteration. The iteration continues until $\Phi$ converges to a stable value (judged as the relative error of the most recent seven iterations’ cost smaller than 0.1%), or to a maximum of 25 iterations.
11. To reduce the likelihood of convergence to a local minimum, the MFA procedure was repeated from at least 15 independently generated initial flux sets, and the solution with the lowest residual sum-of-squares cost was selected.

***A.2. Determine the Confidence Intervals (C.I.) of Metabolic Fluxes***

This procedure is similar to the aforementioned flux computation algorithm, but with modification as listed below.

To determine the C.I. upper bound $\mathrm{UB}$:

- At step 4, start with the optimal flux solution $\boldsymbol{u=u}_{\boldsymbol{0}}\boldsymbol{=}\boldsymbol{u}_{optimal}$, with flux $i$ set to a value that deviates from the optimal solution by step size $h$. Let $h=v_{i\_optimal}$ (i.e., a deviation amount by the flux value, or a 100% deviation), and $v_{i}=v_{i0}=v_{i\_optimal}+h$.
- At step 6, calculate the objective value, which we denote as ${\Phi(\boldsymbol{u})|}_{v_{i}=v_{i}0}$. Compare it with the threshold $T$ defined as

$$T=\Phi\left( \boldsymbol{u}_{optimal} \right)+\frac{F\left( 1, n-p \right)}{n-p}\boldsymbol{\cdot}\Phi\left( \boldsymbol{u}_{optimal} \right)$$

where $\Phi\left( \boldsymbol{u}_{optimal} \right)$ is the objective value obtained with the optimal fluxes; *n* the number of independent measurement, i.e., the row number of $\mathbf{D}$; $F\left( 1, p \right)$ the F-statistic with degree of freedoms of 1 and *p*, equal to 4.02 at 95% confidence level.

- If ${\Phi(\boldsymbol{u})|}_{v_{i}=v_{i}0}<T$, update $v_{i0}=v_{i\_optimal}+2\boldsymbol{\cdot}h$, $v_{i\_optimal}+3\boldsymbol{\cdot}h$… $v_{i\_optimal}+a\boldsymbol{\cdot}h ,$ until ${\Phi(\boldsymbol{u})|}_{v_{i}=v_{i\_optimal}+a\boldsymbol{\cdot}h}\geq T$.
  - If ${\Phi(\boldsymbol{u})|}_{v_{i}=v_{i\_optimal}+a\boldsymbol{\cdot}h}=T$, then $\mathrm{UB}\boldsymbol{=}v_{i\_optimal}+a\boldsymbol{\cdot}h$.
  - If ${\Phi(\boldsymbol{u})|}_{v_{i}=v_{i\_optimal}+a\boldsymbol{\cdot}h}>T$, the $\mathrm{UB}$ is locked within the interval $[ L=v_{i\_optimal}+a\boldsymbol{\cdot}h$, ${R=v}_{i\_optimal}+(a-1)\boldsymbol{\cdot}h$ ], with $L$ and $R$ being the left and right boundary of the interval. Now the $\mathrm{UB}$ is then successively approached within this interval using a binary search algorithm, until ${\Phi(\boldsymbol{u})|}_{v_{i}=v_{i}0}$ converges to $T$; here we use 7 steps of binary search iterations.

To determine the lower bound of the confidence interval, the binary search is conducted in a similar manner starting from the range of $[ L=0$, ${R=v}_{i\_optimal}$].

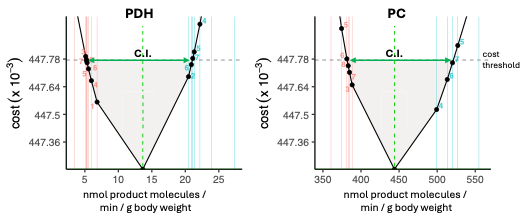

**Illustration 1. Determination of C.I. with binary search.** The green dashed line indicates the optimal fit. The vertical lines indicate fluxes tested at each step, with blue lines for search of C.I. upper bound, and red lines for C.I. lower bound, and the associated numbers mark the binary search index at each side. Some of the initial search steps led to high cost beyond the displayed range and not shown.

**Supplementary Note B**

**Reactions and Carbon Atom Transitions**

**B.1. Reactions and carbon atom transitions for the endogenous metabolic network**

Reactions and carbon atom transitions for the full model of the refed state are shown in **Table B1**. This table is used to construct the stoichiometric matrix and to model carbon transition using the EMU framework. The reaction and transition tables for other models can be found in the accompanying GitHub depository.

**Table B1.** Reactions and carbon atom transitions of the metabolic network.

| **No.** | **reactions** | **Carbon atom transition** | **Metabolism** |
| --- | --- | --- | --- |
| 1 | TAGgly.W -> Glycerol.Blood ^*^ | abc -> abc | Lipolysis and  TAG-FA cycle |
| 2 | Glycerol.Blood -> sink | abc -> abc |  |
| 3 | TAGLino.W -> Lino.Blood ^*^ | ab -> ab ^§^ |  |
| 4 | Lino.Blood -> sink | ab -> ab ^§^ |  |
| 5 | Lac.Blood -> Pyr.Lv_c_ | abc -> abc | Hepatic TCA |
| 6 | Pyr.Lv_c_ -> Lac.Blood | abc -> abc |  |
| 7 | Pyr.Lv_c_ -> Pyr.Lv_m_ | abc -> abc |  |
| 8 | Pyr.Lv_m_ -> AcCoA.Lv + CO2.Blood | abc -> bc + a |  |
| 9 | srcAcCoA -> AcCoA.Lv | ab -> ab |  |
| 10 | Lino.Blood -> AcCoA.Lv | ab -> ab ^§^ |  |
| 11 | TAGLino.Lv -> AcCoA.Lv | ab -> ab ^§^ |  |
| 12 | OAA.Lv + AcCoA.Lv -> Cit.Lv | abcd + ef -> dcbfea |  |
| 13 | Cit.Lv -> aKG.Lv + CO2.Blood | abcdef -> abcde + f |  |
| 14 | aKG.Lv -> Suc.Lv + CO2.Blood | abcde -> bcde + a |  |
| 15 | Suc.Lv -> Mal.Lv | abcd -> abcd |  |
| 16 | Mal.Lv -> OAA.Lv | abcd -> abcd |  |
| 17 | OAA.Lv ->Mal.Lv | abcd -> abcd |  |
| 18 | Mal.Lv -> Suc.Lv | abcd -> abcd |  |
| 19 | Mal.Lv -> Pyr.Lv_m_ + CO2.Blood | abcd -> abc + d |  |
| 20 | Pyr.Lv_m_ + CO2.Blood -> OAA.Lv | abc + d -> abcd | Hepatic pyruvate cycle, gluconeogenesis,  and glycogenolysis |
| 21 | OAA.Lv -> PEP.Lv + CO2.Blood | abcd -> abc + d |  |
| 22 | PEP.Lv -> GAP.Lv | abc -> abc |  |
| 23 | PEP.Lv -> Pyr.Lv_c_ | abc -> abc |  |
| 24 | GAP.Lv -> DHAP.Lv | abc -> abc |  |
| 25 | Glycerol.Blood -> DHAP.Lv | abc -> abc |  |
| 26 | DHAP.Lv -> GAP.Lv | abc -> abc |  |
| 27 | GAP.Lv + DHAP.Lv -> Glc.Lv | abc + def -> fedabc |  |
| 28 | Glycogen.Lv -> Glc.Lv ^†^ | abcdef -> abcdef |  |
| 29 | Glc.Lv -> Glc.Blood | abcdef -> abcdef |  |
| 30 | Glc.Blood -> sink | abcdef -> abcdef | muscle glycolysis |
| 31 | Glc.Blood -> GAP.M + DHAP.M | abcdef -> def + cba |  |
| 32 | DHAP.M -> GAP.M | abc -> abc |  |
| 33 | GAP.M -> PEP.M | abc -> abc |  |
| 34 | PEP.M -> Pyr.M_c_ | abc -> abc |  |
| 35 | Glycogen.M -> Pyr.M_c_ | abc -> abc |  |
| 36 | Pyr.M_c_ -> Lac.Blood | abc -> abc |  |
| 37 | Lac.Blood -> Pyr.M_c_ | abc -> abc | Muscle TCA |
| 38 | Pyr.M_c_ -> Pyr.M_m_ | abc -> abc |  |
| 39 | Pyr.M_m_ + CO2.Blood -> OAA.M | abc + d -> abcd |  |
| 40 | Pyr.M_m_ -> AcCoA.M + CO2.Blood | abc -> bc + a |  |
| 41 | srcAcCoA -> AcCoA.M | ab -> ab |  |
| 42 | Lino.Blood -> AcCoA.M | ab -> ab ^§^ |  |
| 43 | OAA.M + AcCoA.M -> Cit.M | abcd + ef -> dcbfea |  |
| 44 | Cit.M -> aKG.M + CO2.Blood | abcdef -> abcde + f |  |
| 45 | aKG.M -> Suc.M + CO2.Blood | abcde -> bcde + a |  |
| 46 | Suc.M -> Mal.M | abcd -> abcd |  |
| 47 | Mal.M -> OAA.M | abcd -> abcd |  |
| 48 | OAA.M -> Mal.M | abcd -> abcd |  |
| 49 | Mal.M -> Suc.M | abcd -> abcd |  |
| 50 | Mal.M -> Pyr.M_m_ + CO2.Blood | abcd -> abc + d |  |
| 51 | Ala.hp -> Pyr.Lv_m_ | abc -> abc | Dietary amino acids  delivered via portal vein |
| 52 | Ser.hp -> Pyr.Lv_m_ | abc -> abc |  |
| 53 | Thr.hp -> Pyr.Lv_m_ | abc -> abc |  |
| 54 | Trp.hp -> Pyr.Lv_m_ | abc -> abc |  |
| 55 | Ile.hp -> AcCoA.Lv | ab -> ab |  |
| 56 | Leu.hp -> AcCoA.Lv | ab -> ab |  |
| 57 | Lys.hp -> AcCoA.Lv | ab -> ab |  |
| 58 | Thr.hp -> AcCoA.Lv | ab -> ab |  |
| 59 | Phe.hp -> AcCoA.Lv | ab -> ab |  |
| 60 | Trp.hp -> AcCoA.Lv | ab -> ab |  |
| 61 | Tyr.hp -> AcCoA.Lv | ab -> ab |  |
| 62 | Arg.hp -> aKG.Lv | abcde -> abcde |  |
| 63 | Glu.hp -> aKG.Lv | abcde -> abcde |  |
| 64 | Gln.hp -> aKG.Lv | abcde -> abcde |  |
| 65 | Ile.hp -> Suc.Lv | abcd -> abcd |  |
| 66 | Val.hp -> Suc.Lv | abcd -> abcd |  |
| 67 | Asp.hp -> Mal.Lv | abcd -> abcd |  |
| 68 | Phe.hp -> Mal.Lv | abcd -> abcd |  |
| 69 | Tyr.hp -> Mal.Lv | abcd -> abcd |  |
| 70 | Asp.hp -> OAA.Lv | abcd -> abcd |  |
| 71 | protein -> Ala.Blood | abc -> abc | Alanine metabolism |
| 72 | Ala.Blood -> sink | abc -> abc |  |
| 73 | Pyr.Lv_c_ -> Ala.Blood | abc -> abc |  |
| 74 | Pyr.M_c_ -> Ala.Blood | abc -> abc |  |
| 75 | Ala.Blood -> Pyr.Lv_c_ | abc -> abc |  |
| 76 | Ala.Blood -> Pyr.M_c_ | abc -> abc |  |
| 77 | protein -> Gln.Blood | abcde -> abcde | glutamine metabolism |
| 78 | Gln.Blood -> sink | abcde -> abcde |  |
| 79 | aKG.Lv -> Gln.Blood | abcde -> abcde |  |
| 80 | aKG.M -> Gln.Blood | abcde -> abcde |  |
| 81 | Gln.Blood -> aKG.Lv | abcde -> abcde |  |
| 82 | Gln.Blood -> aKG.M | abcde -> abcde |  |
| 83 | AcCoA.Lv -> AcCoA2.Lv ^‡^ | ab -> ab | ketogenesis |
| 84 | AcCoA.Lv + AcCoA2.Lv -> AACoA.Lv ^‡^ | ab + cd -> abcd |  |
| 85 | AACoA.Lv + AcCoA.Lv -> HMGCoA.Lv | abcd + ef -> febcda |  |
| 86 | HMGCoA.Lv -> AcAct.Lv + AcCoA.Lv | abcdef -> abcf + de |  |
| 87 | AcAct.Lv -> HB.Blood | abcd -> abcd |  |
| 88 | HB.Blood -> sink | abcd -> abcd |  |
| 89 | HB.Blood -> AcAct.Lv | abcd -> abcd | Ketone oxidation |
| 90 | HB.Blood -> AcAct.M | abcd -> abcd |  |
| 91 | AcAct.Lv -> AACoA.Lv | abcd -> abcd |  |
| 92 | AACoA.Lv -> AcCoA.Lv + AcCoA3.Lv ^‡^ | abcd -> ab + cd |  |
| 93 | AcCoA3.Lv -> AcCoA.Lv ^‡^ | ab -> ab |  |
| 94 | AcAct.M -> AACoA.M | abcd -> abcd |  |
| 95 | AACoA.M -> AcCoA.M + AcCoA3.M ^‡^ | abcd -> ab + cd |  |
| 96 | AcCoA3.M -> AcCoA.M ^‡^ | ab -> ab |  |
| 97 | CO2.Blood -> sink | a -> a | Exhale |
| 98 | Suc.Lv + Suc2.Lv -> Suc.Lv + Suc2.Lv ^¶^ | abcd + efgh -> efgh + dcba | Carbon scramble |
| 99 | Suc.M + Suc2.M -> Suc.M + Suc2.M ^¶^ | abcd + efgh -> efgh + dcba |  |

**Abbreviations:** TAGgly, glycerol esterified in triacylglycerol (TAG); TAGLino, linoleate esterified in TAG; Lino, linoleate; Lac, lactate; Pyr, pyruvate; AcCoA, acetyl-CoA; OAA, oxaloacetate; Cit, citrate; aKG, α-ketoglutarate; Suc, succinate; Mal, malate; PEP, phosphoenolpyruvate; GAP, glyceraldehyde 3-phosphate; DHAP, dihydroxyacetone phosphate; Glc, glucose; Ala, alanine; Ser, serine; Thr, threonine; Trp, tryptophan; Ile, isoleucine; Leu, leucine; Lys, lysine; Phe, phenylalanine; Tyr, tyrosine; Arg, arginine; Glu, glutamate; Gln, glutamine; Val, valine; Asp, aspartate; srcAcCoA, unassigned acetyl-CoA source; AcCoA2 and AcCoA3, computational aliases representing additional acetyl-CoA molecules; AACoA, acetoacetyl-CoA; HMGCoA, 3-hydroxy-3-methylglutaryl-CoA; AcAct, acetoacetate; HB, 3-hydroxybutyrate; sink, removal from the modeled system (e.g., deposited in storage pools) .

**Compartment designations:** Lv, liver; M, lumped peripheral tissue compartment; Blood, circulating blood compartment; hp, hepatic portal vein; W, white adipose tissue. For pyruvate, the terminal lowercase suffixes c and m distinguish the cytosolic and mitochondrial pools, respectively; for example, Pyr.Lv_c_ and Pyr.Lv_m_ denote cytosolic and mitochondrial pyruvate in the liver.

^*^ For models involving pulse-chase experiments, the boundary inputs of circulating glycerol and linoleate are represented as TAGgly and TAGLino, respectively, allowing their labeling to be specified independently (see section B.3 for further discussion). However, for models without pulse-chase component, these two biochemically distinct substrates (glycerol backbone and fatty acyl chains) can be computationally represented by a single unlabeled source TAG (as in the base model for the fasted state), resulting in a simpler metabolic network and slightly faster computation.

^§^ In different tracing experiment, fatty acids were either unlabeled (DNL-derived partial labeling if any was minimal) or uniformly labeled. Therefore, fatty acids were considered as acetyl-CoA equivalents.

^†^ “Glycogen” in liver refers to a lumped unlabeled source for glucose, and refers to glycogen in fasting but mostly the dietary glucose in the refed state. Glycogen in muscle refers to the intracellular glycogen molecules as a source of glycolysis and circulating lactate.

^‡^ Most biochemical reactions in the model involve one or two reactants, each with a stoichiometric coefficient of one. For simplicity, the computational framework was designed around this reaction structure and does not directly accommodate repeated molecules of the same reactant within a single reaction. The condensation of two acetyl-CoA molecules to form acetoacetyl-CoA, and the corresponding reverse reaction, however, represents an exception. Therefore, AcCoA2 and AcCoA3 were introduced as arbitrary computational aliases for additional acetyl-CoA molecules, allowing the reaction to be represented within the existing framework.

^¶^ To represent carbon scrambling in succinate without fractional atom-transition coefficients, a second computational succinate pool, Suc2, was introduced as an equivalent alias of succinate. The exchange reaction swaps the two succinate molecules while reversing the carbon order of one molecule ($abcd\to dcba$). This exchange flux was fixed at a value significantly larger than the other metabolic fluxes, approximating complete carbon scrambling due to the molecular symmetry of succinate.

**B.2. Reactions and carbon atom transitions for infused ^13^C-tracers**

The reactions and carbon atom transitions for infused tracers are shown below in **Table B2**. The infused tracer enters the metabolic network as both a reactant and a product (distinct from the case of pulse-chase and diet-based tracing in the computational setup). For each infused ^13^C-tracer, as animals received the tracer at the same normalized infusion rate (or normalized numerically), isotopologue simulation was performed jointly for all biological replicates as a batch, while the measured labeling data from each animal were retained as separate observations in model fitting.

**Table B2.** Reactions and carbon atom transitions for the ^13^C-tracer infusion.

| **No.** | **reactions** | **Carbon atom transitions** | **tracer** |
| --- | --- | --- | --- |
| 100 | ^13^C-Glc -> Glc.Blood | abcdef -> abcdef | ^13^C-Glc |
| 101 | ^13^C-Glycerol -> Glycerol.Blood | abc -> abc | ^13^C-Glycerol |
| 102 | ^13^C-Lac -> Lac.Blood | abc -> abc | ^13^C-Lac |
| 103 | ^13^C-Ala -> Ala.Blood | abc -> abc | ^13^C-Ala |
| 104 | ^13^C-Gln -> Gln.Blood | abcde -> abcde | ^13^C-Gln |
| 105 | ^13^C-Lino -> Lino.Blood | ab -> ab | ^13^C-Lino |
| 106 | ^13^C-HB -> HB.Blood | abcd -> abcd | ^13^C-HB |

**B.3. Reactions and carbon atom transitions for ^13^C-pulse-chase and dietary protein tracing**

Despite the kinetic nature of the pulse-chase experiment, samples collected at each time point were treated as representing a pseudo-steady state. Because hepatic TAG turnover is much slower than the turnover of circulating metabolites and TCA cycle intermediates, we considered the labeling of these rapidly turning-over pools to reflect the hepatic TAG labeling present at each sampling time. In other words, for each measured hepatic TAG labeling state, the labeling of the other metabolites was assumed to have reached a pseudo-steady state. We therefore fitted the time-course data using our steady-state MFA framework, *with hepatic TAG treated as a boundary substrate input*. Specifically, hepatic TAG labeling was set to the measured TAG labeling at each time point, whereas white adipose tissue TAG-linoleate labeling was set to the measured linoleate labeling in blood (equivalent to and in replace of the tracer infusion input). Importantly, the labeling of circulating glycerol by the TAGgly was set to zero.

Because of differences in sampling time points and biological variability, the substrate input labeling differed among individual animals. Therefore, animal replicate-specific pseudo-tracers were introduced (**Table B3**), with their tracer infusion rate set to zero. The boundary substrate labeling was fixed to the experimentally measured values rather than estimated during optimization.

For dietary ^13^C-protein tracing, amino acids measured in the hepatic portal vein were treated as boundary substrates feeding into the metabolic network. Likewise, their labeling was fixed to the experimentally measured values; in all other tracer experiments, these hepatic amino acids were specified as unlabeled.

**Table B3.** Reactions and carbon atom transitions for pulse-chase and dietary ^13^C-tracer input.

| **No.** | **reactions** | **Carbon atom transitions** | **tracer** |
| --- | --- | --- | --- |
| 107 | ^13^C-LinoKin*A* -> AcCoA.Lv | ab -> ab | ^13^C-LinoKin*A* |
| 108 | ^13^C-LinoKin*B* -> AcCoA.Lv | ab -> ab | ^13^C-LinoKin*B* |
| 109 | ^13^C-LinoKin*C* -> AcCoA.Lv | ab -> ab | ^13^C-LinoKin*C* |
| 110 | ^13^C-LinoKin*D* -> AcCoA.Lv | ab -> ab | ^13^C-LinoKin*D* |
| 111 | ^13^C-LinoKin*E*-> AcCoA.Lv | ab -> ab | ^13^C-LinoKin*E* |
| 112 | ^13^C-LinoKin*F* -> AcCoA.Lv | ab -> ab | ^13^C-LinoKin*F* |
| 113 | ^13^C-LinoKin*G* -> AcCoA.Lv | ab -> ab | ^13^C-LinoKin*G* |
| 114 | ^13^C-LinoKin*H* -> AcCoA.Lv | ab -> ab | ^13^C-LinoKin*H* |
| 115 | ^13^C-LinoKin*I* -> AcCoA.Lv | ab -> ab | ^13^C-LinoKin*I* |
| 116 | ^13^C-LinoKin*J* -> AcCoA.Lv | ab -> ab | ^13^C-LinoKin*J* |
| 117 | ^13^C-hpAA*b* -> AcCoA.Lv | ab -> ab | ^13^C-hpAA*b* |
| 118 | ^13^C-hpAA*c* -> AcCoA.Lv | ab -> ab | ^13^C-hpAA*c* |
| 119 | ^13^C-hpAA*d* -> AcCoA.Lv | ab -> ab | ^13^C-hpAA*d* |
| 120 | ^13^C-hpAA*e* -> AcCoA.Lv | ab -> ab | ^13^C-hpAA*e* |
| 121 | ^13^C-hpAA*f* -> AcCoA.Lv | ab -> ab | ^13^C-hpAA*f* |
| 122 | ^13^C-hpAA*j* -> AcCoA.Lv | ab -> ab | ^13^C-hpAA*j* |
| 123 | ^13^C-hpAA*k*-> AcCoA.Lv | ab -> ab | ^13^C-hpAA*k* |
| 124 | ^13^C-hpAA*l* -> AcCoA.Lv | ab -> ab | ^13^C-hpAA*l* |
